# Biogeography and intraspecific trait variation shape differences in bumblebee functional diversity despite similar richness across Japan

**DOI:** 10.64898/2026.12.09.771834

**Authors:** Megan Mei Yan Low, Fumiko Ishihama, Stefano Mammola, Maki N. Inoue, Tomoyuki Yokoi, Jun Yokoyama, Jamie M. Kass

**Affiliations:** Graduate School of Life Sciences, Tohoku University, Sendai, Miyagi, Japan; Biodiversity Division, National Institute for Environmental Studies, Tsukuba, Ibaraki, Japan; Water Research Institute (IRSA), Molecular Ecology Group, National Research Council (CNR), Verbania, Italy; Department of Agriculture, Tokyo University of Agriculture and Technology, Tokyo, Japan; Graduate School of Science and Technology, University of Tsukuba, Ibaraki, Japan; Faculty of Science, Yamagata University, Yamagata, Japan

**Keywords:** hypervolume, insect, intraspecific, macroecology, pollinator, robustness, species distribution model, trait

## Abstract

1. Pollination services are promoted by the functional trait diversity (FD) of pollinator communities, so identifying spatial patterns of FD can help us more accurately map these services. However, correlations with species richness can obscure these patterns, especially for communities separated by biogeographical barriers that may have similar richness yet contrasting FD.
2. The Tsugaru Strait in Japan is such a boundary separating bumblebees in Hokkaido from temperate Japan, leading to distinct regional pools that include restricted subspecies. We used this as a natural experiment to test how compositional and subspecific differences shape how FD relates to richness between islands. Using species distribution models for 17 bumblebee taxa and kernel-density hypervolumes built from > 1400 individual worker measurements spanning 12 morphological traits, we mapped species richness and community FD standardized effect sizes (FD_SES_) across the archipelago, simulated species extinctions to assess functional robustness, and examined the effects of trait variation and methodological uncertainty.
3. The Hokkaido species pool occupied 75% of the total trait space compared to 94% for temperate Japan. For communities between islands with similar richness, temperate Japan showed more functional overdispersion, while Hokkaido was largely underdispersed. These macroscale functional patterns remained robust after accounting for uncertainty in richness estimations. Conspecific subspecies separated by the strait had relative contributions to FD that were up to twice as high, with subspecies divergence comparable to interspecific differences in some taxa. Moreover, relative contribution was not significantly correlated with intraspecific trait variation or range size, demonstrating that uniqueness in multivariate trait space, rather than trait variance or broad distribution alone, determine a taxon’s functional role. Simulated species extinctions showed that functional robustness increased with richness but declined with FD_SES_, so species-poor yet functionally distinct communities were most vulnerable to species loss.
4. Our results demonstrate that subspecific divergence and individual-level trait variation across a biogeographical boundary shape how pollinator FD relates to species richness. These findings highlight that biodiversity conservation under global change must look beyond species richness to protect functionally distinct communities and the ecosystem services they provide.

## Introduction

A majority of the world’s flowering plants are pollinated by animals, mostly insects (Ollerton et al., 2011). In addition to driving plant diversity patterns, insect pollination provides a key ecosystem service by strengthening agricultural food production and security. These services are promoted and maintained by pollinator communities with a wide range of functional traits such as body length, foraging behavior, and mouthpart characteristics (Woodcock et al., 2019). For example, although much agricultural pollination relies on domesticated honeybees (e.g., *Apis mellifera*), recent research has shown that higher diversity of wild bee populations results in improvements to crop pollination (Winfree et al., 2018; Dainese et al., 2019), and there is much evidence that these relationships are driven by the variation in functional traits among species, or functional diversity (Woodcock et al. 2019). Moreover, functional diversity (hereafter “FD”) can boost resilience of communities against environmental stressors and anthropogenic change (e.g., Buchholz et al., 2020), and redundancy in functional traits can buffer communities against functional loss from population declines or species extinctions (Mouillot et al., 2014). But as important as FD is for pollination, there is a persistent deficit of knowledge about its spatial patterns to guide conservation priorities (Gagic et al., 2015).

Functional traits are derived from phenotypical measurements and can be categorized into variables explaining morphology, feeding, life history, physiology, and behavior, among others (Moretti et al., 2017). In bees, traits related to resource partitioning and flower use can have direct relationships with the pollination services they provide (Inoue & Yokoyama, 2006). For example, as foraging efficiency is higher when proboscis length and floral corolla tube lengths match (Inouye, 1980; Klumpers et al., 2019), bee communities with higher variation in proboscis length should be able to use more plant species efficiently. It has also been shown that bee workers with larger body size are better at foraging in lower ambient temperatures than smaller ones but are more prone to overheating in warmer weather (Heinrich, 1975). Body size can also inform foraging range, as larger bee species forage over greater distances (Greenleaf et al., 2007). Intraspecific functional trait variation also affects species fitness, distributions, and ecosystem functioning (Palacio et al., 2025), though only a fraction of studies on FD account for it (Fitzgerald et al., 2022). This is due to the difficulties and costs of assembling intraspecific trait databases, limitations imposed by binary or categorical variables, and the impracticality of scaling up to larger geographical extents (Palacio et al., 2025).

Studies in functional ecology have increasingly used trait data and methods from biogeography and macroecology to predict and map estimates of FD over broad spatial extents to examine regional differences, relationships with species richness, and environmental factors. Increasingly, studies have begun to combine species distribution models (SDMs) and functional-based approaches to map convergence and divergence between spatial patterns of taxonomic and functional diversity (e.g., Martín-Regalado et al., 2019; Cancellario et al., 2022; Andrade-Silva et al., 2024, Suzuki-Ohno et al. 2024). A recent approach using probabilistic hypervolumes makes estimations based on kernel density and maps multidimensional trait spaces capturing intraspecific and subspecific trait variation that is lost when using species-level trait means (Mammola & Cardoso 2020).

Bees in particular are facing imminent threats from global change, which is expected to alter their FD patterns and impact pollination services. Parasites and pathogens (e.g., *Varroa destructor*) can disproportionately affect certain species and trait groups (Figueroa et al., 2021), leading to declines in FD through non-random species loss. Climate change can alter FD for bees by posing direct physiological and morphological impacts (Maebe et al., 2021), such as shifts in proboscis length (Miller-Struttmann et al., 2015) and body size (Gérard et al., 2020). Functional diversity also responds negatively to land-use change, such as grassland fragmentation and loss of flower coverage in urban areas (Buchholz et al., 2020). As geographical patterns of pollinator FD are poorly known, it is crucial to map estimates at regional scales to inform conservation priorities in the face of global change.

Here, we used SDMs and probabilistic hypervolumes to predict and map patterns of richness, multivariate FD and functional robustness across the Japanese archipelago for bumblebees, a key pollinator group in the temperate and boreal zones. Japan represents an ideal study system for macroscale analyses given its broad latitudinal gradient and diverse environments. The Tsugaru Strait between the central island Honshu and northern island Hokkaido forms a biogeographical boundary called Blakiston’s Line that separates faunal distributions in Japan, resulting in bumblebee subspecies exclusive to each region and largely distinct regional species pools (Ohara, 2009; Kinota et al., 2013). As richness north and south of the strait are comparable, this presents a natural experiment to test whether subspecific divergence and compositional turnover drive differences in FD patterns across this boundary. Further, ranges of native bumblebees in Japan have shrunk over the past 25 years, causing concern about stability of pollination service provisions (Suzuki-Ohno et al., 2020). Here, we (1) modeled the potential distributions of Japan’s bumblebee species and subspecies, then combined the predictions to estimate community composition per grid cell. Next, we (2) calculated FD per community using hypervolume models fit to multivariate trait data to determine geographic patterns of FD and how it decouples with richness. We also (3) quantified intraspecific functional variation and contributions to total functional diversity, as well as (4) simulated extinctions to calculate functional robustness per predicted community. Finally, we (5) mapped methodological uncertainty in richness estimates to identify areas with high prediction confidence for geographic patterns of bumblebee FD.

## Materials and Methods

### Study area

We defined the study extent as the Japanese archipelago (between 127–149° E and 29–46° N) excluding the Ryukyu Islands and the species exclusive to those areas, where bumblebees are not distributed. We gathered occurrence data for 13 bumblebee species native to Japan; *Bombus ardens*, *B. beaticola*, *B. diversus*, and *B. hypocrita* were split into subspecies (*n* = 8) with separate ranges spanning the islands of temperate Japan (Honshu, Shikoku, and Kyushu), and those restricted to the cooler, northern island of Hokkaido. The one exception is *B. honshuensis*, which ranges across both regions. These subspecies were considered as distinct species for this study because it is likely they have distinct morphological traits. Within Japan, we excluded *B. ardens tsushimanus*, which is exclusive to the island of Tsushima and thus has a very small range, as well as *B. florilegus*, *B. norvegicus japonicus*, *B. d. deuteronymus*, and *B. cryptarum florilegus* due to the lack of sufficient trait data and occurrence records. Finally, although the historical range of *B. pseudobaicalensis* extended from Hokkaido to northern Honshu (Ito & Munakata, 1980; Kinota et al., 2013), we assigned it exclusively to Hokkaido due to the absence of occurrence data in Honshu.

### Species data

We obtained occurrence records from the Hanamaru-Maruhana National Census (Suzuki-Ohno et al., 2017, 2021), an expert-curated Japanese citizen science database of bee photographs, and the Global Biodiversity Information Facility (GBIF; gbif.org, 2025). We then filtered out GBIF records with coordinates georeferencing errors (i.e., those located in the ocean or centroids of cities or prefectures), and removed records with coordinate uncertainty > 10 km using the R package *CoordinateCleaner* (Zizka et al., 2019). We spatially thinned all occurrence data to ensure only one record per grid cell of the environmental variables (explained below) using the R package *terra* 1.7-78 (Hijmans, 2025).

We obtained continuous trait data for individual workers for each species and subspecies from Inoue & Yokoyama (2006) and Inoue et al. (2008). Bumblebee workers (*n* = 1431) were collected throughout the Tohoku region in Japan during 1998, in the Iburi and Hidaka regions of Hokkaido during 1998–2005, and in Nagano prefecture (Yokoyama, unpublished data from 2005–2012). Traits obtained include those related to the proboscis: head, prementum, glossa and proboscis length; and those related to the body: head width, mesosoma and metasoma lengths, and body size, which was estimated from the intertegular span using the equation described by Cane (1987). We also obtained categorical traits from the field guide “The Bumblebees of Japan” (Kinota et al., 2013), including pollen storage and nest size (factor), nesting period (ordinal factor), and nesting location, which was classified into surface, underground, trees, manmade infrastructures, and rocks using fuzzy binary factors (Table 1).

**Table 1.** Traits used for functional diversity estimates in this study, indicating the grouping and data type used for weighted Gower’s distance estimation. Traits were grouped based on type of biological information they represent. Each group has equal weights, and traits within groups also have equal weights.

| **Group** | **Trait** | **Data type** | **Ecological function** |
|---|---|---|---|
| **Proboscis related traits** | Head length | Numeric | 1. Foraging efficiency and speed of pollination higher when proboscis length and floral corolla tube lengths match (Harder, 1983; Inouye, 1980; Klumpers et al., 2019).<br>2. Bee communities with wider range of tongue lengths can pollinate broader range of plant species. |
|  | Prementum | ″ |  |
|  | Glossa | ″ |  |
|  | Proboscis | ″ |  |
| **Body size related traits** | Head width | Numeric | 1. Larger bee workers better at foraging at lower temperatures than smaller ones but more prone to overheating in warmer weather (Heinrich, 1975).<br>2. Related to foraging range, larger bee species forage over greater distances (Greenleaf et al., 2007). |
|  | Mesosoma | ″ |  |
|  | Metasoma | ″ |  |
|  | Body size | ″ |  |
| **Nesting properties** | Pollen storage | Factor | Affects position of larvae within chamber and amount of food they receive (Goulson, 2010; Sladen, 2014). |
|  | Nest size | ″ | Related to strength of colony and potential for pollination and honey production (Nasr et al., 1990). |
|  | Nesting period | Ordinal factor | Determines seasonal timing during which species is active. |
| **Nesting location** | Land surface | Fuzzy binary factor | 1. Related to habitat suitability, preference, availability and multigenerational dispersal.<br>2. Affects ecosystem services apart from pollination. For example, ground-nesting bees contribute to soil functions such as soil bioturbation and chemical and biological properties (Tschanz et al., 2025). |
|  | Underground | ″ |  |
|  | On trees | ″ |  |

### Environmental variables

We assembled environmental predictors for climate, land cover, topography, and solar radiation at the 5 arcminute (∼10 km) resolution to use as predictors for species distribution models. We downloaded 19 long-term average bioclimatic variables at this resolution from WorldClim 2.1 (Fick & Hijmans, 2017); elevation data from the Shuttle Radar Topography Mission (Jarvis, 2008); tree-cover, cropland and built-up land-use proportions for 2020 from the European Space Agency (Zanaga et al., 2022); and long-term mean annual solar radiation (2007-2018) from the Global Solar Atlas 2.0 (World Bank Group et al., 2019). To avoid spatial artifacts and focus on broad-scale biodiversity patterns, we resampled finer-scale rasters to a common 5-arcminute resolution using the resample function (bilinear) in the *terra* package. We removed variables with high collinearity while retaining those identified as important for predicting bumblebee distributions; see Section S1 for details.

### Species distribution modeling

To estimate bumblebee community composition per grid cell, we predicted species’ potential distributions using SDMs following best practices for modeling and evaluation (Kass et al. 2025). We used the machine-learning algorithm Maxent (Phillips et al. 2017), a presence-background modeling approach, implemented with the R package *maxnet* v0.1.4 (Phillips, 2021). We sampled background records for each species within an extent defined by a 500 km buffer delineated around the occurrence records. In cases where species or subspecies are known to be restricted to temperate Japan or Hokkaido, we restricted background sampling to the respective region. For each species, we prevented overfitting by tuning model complexity, which involves building multiple models with different hyperparameter settings to select those with optimal fits to the data (details in Section S2), using the R package *ENMeval* v2.0.5 (Kass et al., 2021).

We evaluated the performance of models for species with more than 20 occurrence records using spatial block cross-validation, which assigns the training and validation data to spatially distinct groups to address existing spatial structure in the data (Radosavljevic & Anderson, 2014). As this often necessitates model extrapolation when predicting withheld data, results indicate the model’s ability to transfer the new conditions (Roberts et al., 2017). For species with fewer records, we implemented leave-one-out (or “jackknife”) cross-validation, as this approach maximizes the training data for low sample sizes (Shcheglovitova & Anderson, 2013). We selected an optimal model for each species based on average model evaluation statistics calculated on the withheld data. More details on model evaluation and selection can be found in Section S2.

We used the tuned models to make continuous predictions of environmental suitability within each species’ background extent using Maxent’s cloglog transformation (values between 0 and 1; Phillips et al. 2017). To estimate community composition per grid cell, continuous predictions need to be thresholded to binary range maps. However, most studies choose thresholds arbitrarily even though this choice can have sizeable effects on the resulting community estimates. To explore this uncertainty, we converted model predictions for each species to binary range maps using three thresholds: the 0-, 5-, and 10-percentile training omission predictions. Each was defined as the percentile of the lowest suitability prediction for the training data to set as a threshold. The 0- and 10-percentile omission values are typically used as data-driven thresholds for SDMs that are liberal and more conservative, respectively (e.g., Radosavljevic & Anderson 2014), while the 5-percentile value was included as an intermediate. For each threshold, we generated a grid-cell × species table and calculated species richness as the number of species predicted per grid cell. For reproducibility, we included an ODMAP metadata file (Zurell et al., 2020) for the SDM workflow in the Supporting Information.

### Community dissimilarity and ordination

For each unique predicted community, we computed the weighted dissimilarity of individual-level traits of all species using weighted Gower’s distances with the R package *gawdis* (De Bello et al., 2021). We chose this distance metric to prevent over-representation of highly correlated and/or categorical traits while taking their variation into account. We grouped all traits into four groups, based on whether they reflect similar biological information. The four groups were defined as traits relating to the proboscis length, body size, life history, and nesting type, where nesting type was defined as a binary fuzzy variable (Table 1). We then implemented a principal coordinates analysis (PCoA) for each weighted Gower’s distance matrix per community to reduce dimensionality and extract the main orthogonal axes of variation with the R package *ape* (Paradis & Schliep, 2019). This step transforms trait dissimilarities into a Euclidean multivariate space for kernel density hypervolume estimation.

### Kernel density hypervolumes and standardized effect sizes

We used probabilistic kernel density hypervolumes to calculate FD (i.e., functional richness) by measuring the volume of the multidimensional trait space for each estimated community using the R package *hypervolume* (Blonder et al., 2024). Kernel density hypervolumes model probability density flexibly in a multivariate space and have been employed recently to measure the volume occupied by trait variables to estimate FD (Mammola & Cardoso, 2020). We did not calculate FD for communities with one or two species (1085 out of 5385 grid cells) because hypervolume constructions would not be robust (Mammola et al., 2024). The hypervolume function incorporates kernel smoothing, which estimates the underlying trait distribution and can reduce sensitivity to sample size differences (Wand & Jones, 1994) that are present in our dataset. Compared to other methods, kernel density hypervolumes can detect high density areas in a trait space where values overlap among species, as well as “holes” with no trait occupancy (Blonder et al., 2016). Kernel density estimation can also make predictions for unsampled regions of the trait space via a smoothing parameter using information from existing data points, making it less sensitive to uneven trait sampling.

We fitted hypervolumes using the first four principal coordinate analysis (PCoA) axes derived from trait data for all predicted communities containing three or more species (Fig. 1). The first four axes were retained and explained 79.5% of the total variance (PC1: 43.2%, PC2: 17.0%, PC3: 14.6%, PC4: 4.69%). Retaining these axes ensured an optimal balance between maximizing functional trait variation and maintaining computational efficiency (Mammola et al., 2024). Hypervolumes were constructed with the Gaussian method, which is less sensitive to extreme values and produces a continuous probabilistic representation of the trait space (Blonder et al., 2018). We additionally constructed hypervolumes for artificial communities comprising all species and subspecies found within each region (temperate Japan and Hokkaido) to explore the maximum theoretical FD achievable with each regional species pool. As kernel density hypervolumes are probability-based, and volume estimates can be slightly different each time, we estimated 50 hypervolumes for each community and used the mean volumes for subsequent analyses.

**Figure 1.**
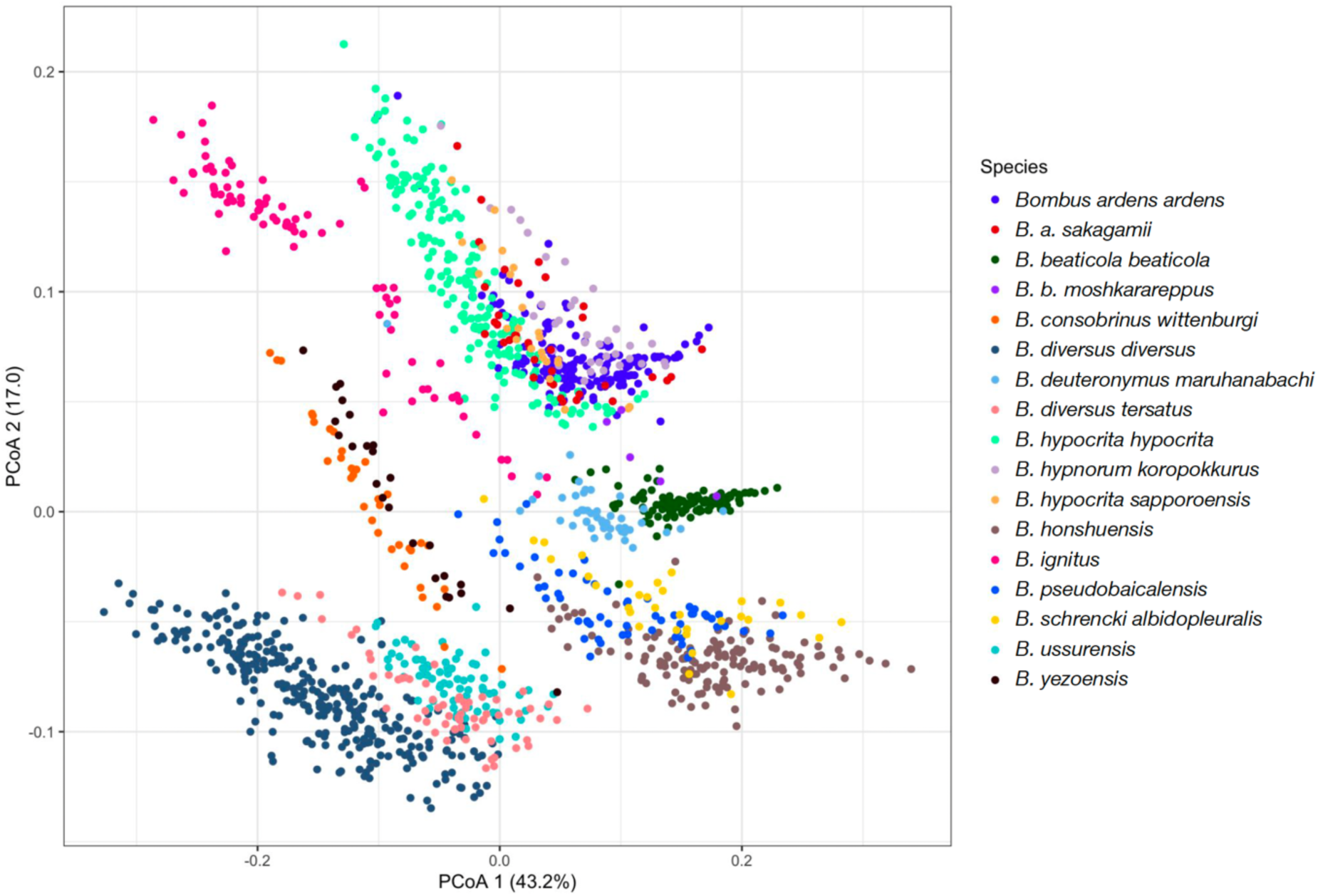
Principal Coordinate Analysis (PCoA) ordination of individual functional trait variation among bumblebee species in this study.

We used standardized effect sizes (SES) to account for the positive correlation between species richness and FD, revealing the effect of trait variation without the influence of richness. The SES compares the measured hypervolume of an observed community to those of a distribution of null communities, where higher or lower values indicate that FD is more over- or underdispersed than expected by chance, respectively. To generate null communities, we first bootstrapped (with replacement) the trait values in the individual-trait table to generate 999 trait datasets with random attributions for each bumblebee individual. We then selected the null trait values for all individuals of species in each predicted community, recalculated the weighted Gower’s distance and PCoA, and constructed a hypervolume model to estimate a null FD value. We finally calculated FD in terms of standardized effect size (FD_SES_) for each predicted community using the empirical FD and the null FD values with the function ses from the R package *BAT* (Cardoso et al., 2024). For reproducibility, we included a metadata file for the FD workflow (Palacio et al., 2022) in the Supporting Information.

We linked the FD_SES_ values to each grid cell based on the predicted communities from the SDMs to map them across the study extent. We then calculated the percentage of overdispersed (positive FD_SES_) and underdispersed (negative FD_SES_) communities to identify geographical trends in FD. Additionally, to visualize areas with notable differences between richness and FD, we separated grid cells into four categories: species richness values higher or lower than median richness, and FD_SES_ values higher or lower than median FD_SES_. Finally, we modeled FD_SES_ as a function of species richness, region, and their interaction with linear models.

### Uncertainty mapping for functional diversity

Each of the three SDM thresholds we implemented (0-, 5-, and 10-percentile) to estimate community composition per grid cell results in different maps of estimated diversity. To visualize geographic patterns in this methodological uncertainty, we calculated the standard deviation of our estimates for species richness and FD_SES_. We then identified areas of high and low uncertainty to consider alongside our diversity estimates.

### Species’ contributions

We estimated the contribution of each constituent species to the trait hypervolume of its predicted community by simulating its extinction and then calculating the average of the difference in volume weighted by species’ predicted range areas. Contribution to functional diversity for species *i* (*C_i_*) was calculated as follows:

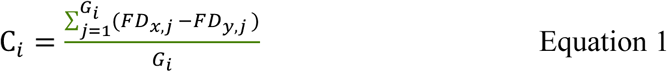

where *FD_x_* is the original functional diversity estimate at grid cell *j*, *FD_y_* is the estimate after the removal of species *i*, and *G_i_* is the number of grid cells with species *i* present. Similar to the original functional diversity estimate *FD_x_*, we ran hypervolumes 50 times and used the mean volumes for *FD_y_*. The relative contribution of each species (*RC_i_*) was then calculated as follows:

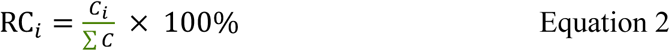

In the dataset we employ here, the number of individual trait records for each bumblebee taxon is different, with the fewest for *B. b. moshkarareppus* (*n* = 5) and the most for *B. d. diversus* (*n* = 299) (Table 2). For our analyses, we chose not to bootstrap or subset the trait data to balance the number of records per species in an effort to more accurately represent the true boundaries of the trait space. However, to test for possible biases that would inflate FD estimates for species with more records, we calculated the correlation between the number of individual trait records per species and the relative contribution to the hypervolumes. To explore whether species in communities with high richness contribute less to FD on average, we calculated the correlation between the relative contribution of each species and the mean species richness across all grid cells with that species present. We used Pearson’s correlation coefficients for normal data (Shapiro-Wilk test: *p* ≥ 0.05) and Spearman’s rank correlations for non-normal data (Shapiro-Wilk test: *p* < 0.05).

**Table 2.** Species and subspecies of native bumblebees in Japan considered in this study, with associated region (temperate Japan or Hokkaido), numbers of occurrence and trait data records at the individual level, their relative contribution to the total functional diversity across Japan, and intraspecific variation.

| **Species** | **Subspecies** | **Region** | **No. of occurrence records** | **No. of trait records** | **FD relative contribution (%)** | **Intraspecific variation** |
|---|---|---|---|---|---|---|
| ***Bombus ardens*** | *ardens* | temperate Japan | 430 | 162 | 1.88 | 0.051 |
|  | *sakagamii* | Hokkaido | 25 | 37 | 2.24 | 0.053 |
| ***Bombus beaticola*** | *beaticola* | temperate Japan | 61 | 127 | 10.37 | 0.040 |
|  | *moshkarareppus* | Hokkaido | 22 | 5 | 4.81 | 0.040 |
| ***Bombus consobrinus*** | *wittenburgi* | temperate Japan | 37 | 35 | 7.39 | 0.055 |
| ***Bombus deuteronymus*** | *maruhanabachi* | temperate Japan | 26 | 46 | 1.50 | 0.037 |
| ***Bombus diversus*** | *diversus* | temperate Japan | 607 | 299 | 7.24 | 0.068 |
|  | *tersatus* | Hokkaido | 117 | 64 | 11.28 | 0.054 |
| ***Bombus honshuensis*** |  | Both | 154 | 139 | 16.92 | 0.059 |
| ***Bombus hypnorum*** | *koropokkurus* | Hokkaido | 47 | 35 | 4.06 | 0.049 |
| ***Bombus hypocrita*** | *hypocrita* | temperate Japan | 259 | 184 | 1.90 | 0.063 |
|  | *sapporoensis* | Hokkaido | 150 | 24 | 2.79 | 0.045 |
| ***Bombus ignitus*** |  | temperate Japan | 177 | 81 | 13.20 | 0.088 |
| ***Bombus pseudobaicalensis*** |  | Hokkaido | 27 | 59 | 2.85 | 0.070 |
| ***Bombus schrencki*** | *albidopleuralis* | Hokkaido | 22 | 32 | 2.84 | 0.071 |
| ***Bombus ussurensis*** |  | temperate Japan | 18 | 77 | 0 | 0.036 |
| ***Bombus yezoensis*** |  | Hokkaido | 20 | 25 | 8.72 | 0.063 |

### Intraspecific variation in species’ traits

To determine the degree of intraspecific variation in species’ traits, we calculated the mean distance of all individual trait measurements to the centroid for each species in the multivariate space defined by the first four PCoA axes using the betadisper function from the R package *vegan* (Oksanen et al., 2024). We assessed whether species differ in their average distance to the centroid with an ANOVA. We also investigated the extent to which sample size influences intraspecific variation estimates by calculating pairwise correlations for species’ intraspecific variation with number of trait records, as well as with relative contribution. Further, as species with high intraspecific variation may have greater plasticity, making them more capable of adapting diverse niche strategies, we also assessed the relationship between intraspecific variation and the estimated range area, or the number of grid cells the respective species occupies, which should increase in size with trait plasticity. Finally, we performed a Wilcoxon test on the betadisper distances to compare functional distances between species and subspecies.

### Functional robustness

We estimated functional robustness by calculating the relative change in trait hypervolume for a predicted community after iteratively removing each constituent species. A community has high robustness if the trait hypervolume shows a small change when constituent species go extinct due to functional redundancy. This is a similar calculation to Equation 1, but this is calculated by iterating over species per predicted community, and it also includes a weighting by species richness. Total functional robustness for grid cell *x* (*R_x_*) is calculated as follows:

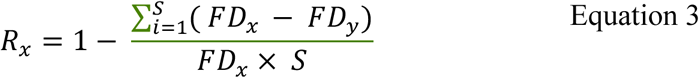

where *S* is the total richness for grid cell *x, FD_x_* is the observed functional diversity estimate for grid cell *x*, and *FD_y_* is the functional diversity estimate after the removal of species *i*.

Values closer to 1 indicate higher robustness of the community to reductions in FD given the extinction of a single constituent species. Communities with one or two species after single species extinctions were removed. We investigated the relationships between functional robustness, FD_SES_, and species richness with pairwise Spearman’s rank correlations.

## Results

### Species distribution models and species richness

After spatial thinning, we retained 1343 bumblebee occurrence records from the Hanamaru-Maruhana National Census and 881 from GBIF (Fig. S1). Specific sample sizes for species’ occurrence records and region assignments are in Table 2. Performance on spatially withheld data for all SDMs was relatively high, indicating good transferability to new environmental conditions, and most optimal models had relatively low complexity (Table S1). Continuous predictions from SDMs and binary maps for all species are shown in Figures S2 and S3, respectively. Variables retained by tuned models per species are shown in Table S2. Predicted bumblebee species richness was highest in the Japanese Alps of central Honshu for temperate Japan and southern Hokkaido, and lowest in western Japan (Shikoku and Kyushu) and northern Hokkaido (Fig. 2a).

**Figure 2.**
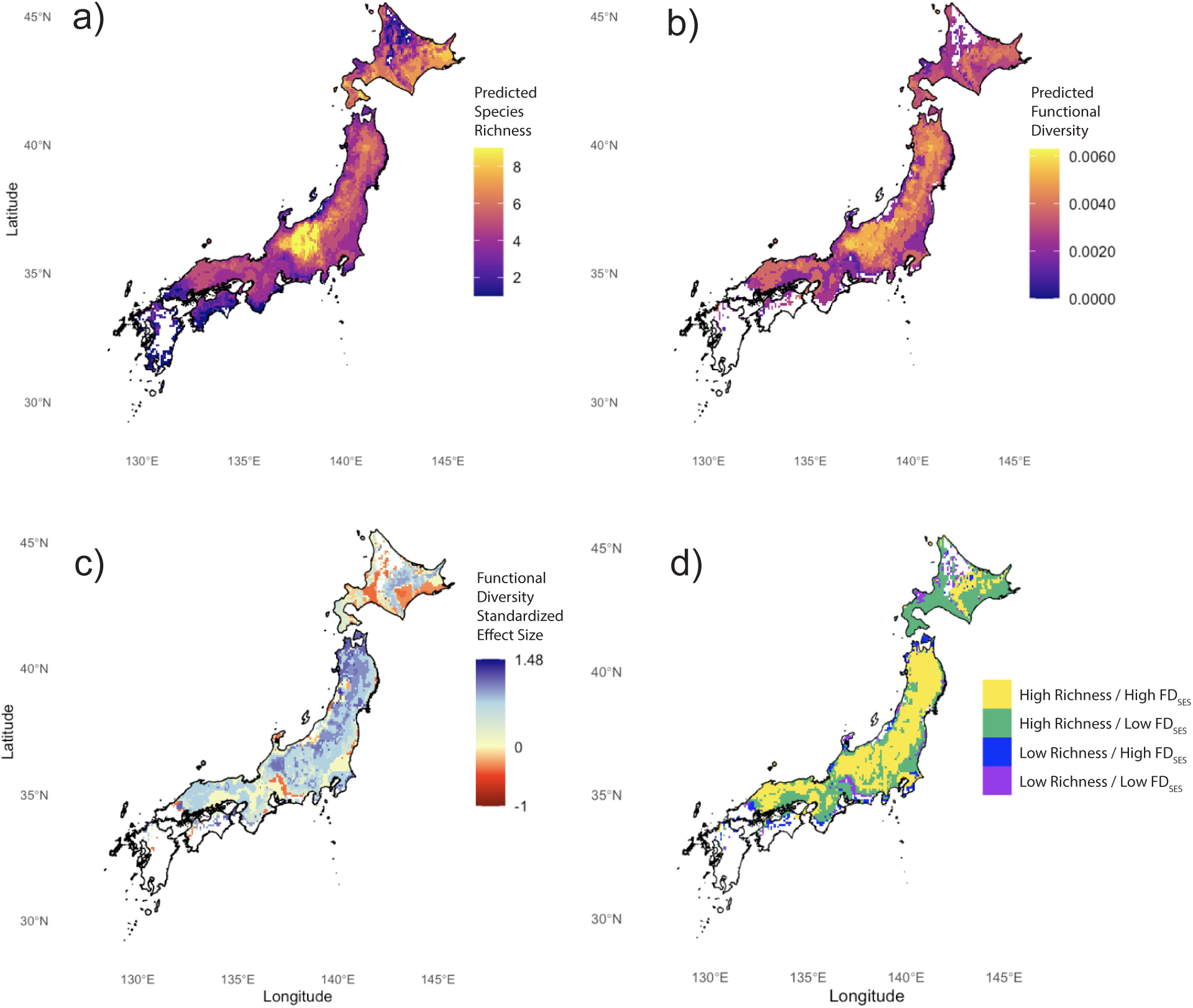
(a) Predicted species richness of the 17 native bumblebee species considered in this study, estimated by summing binary range predictions from SDMs (thresholded at 5-percentile predicted suitability). (b) Predicted functional diversity of native bumblebee communities, where values represent the hypervolume of the shared trait space. (c) Predicted standardized effect sizes for functional diversity (FD_SES_), where higher positive values indicate more functional overdispersion and negative values more functional underdispersion. (d) Bivariate quadrant map visualizing areas with notable differences between richness and functional diversity.

### Functional diversity

Here we will discuss results for the 5-percentile SDM threshold; FD maps for other thresholds can be found in Figure S4. Functional diversity was highest in the mountainous areas of central and northern Honshu (Fig. 2b). Estimates of FD_SES_ were highest in central and northeastern Honshu, and the rest of temperate Japan mainly showed overdispersion (positive values; Fig. 2c). On the other hand, much of southern Hokkaido where richness was highest showed underdispersion (negative values; Fig. 2c), with the exception of central, high-elevation areas that were slightly overdispersed (Fig. 2c). Areas with low richness yet high FD_SES_ were scattered around coastal areas including the northernmost tip of Honshu (Aomori prefecture) and high-elevation areas of Shikoku (Fig. 2d).

The maximum hypervolume based on trait data from all individuals of 17 species and subspecies was 0.00545, hereafter “max FD” (Fig. 3). In comparison, a hypervolume for all species distributed in temperate Japan had a volume of 0.0051 (94.4% of max FD) and for those distributed in Hokkaido a volume of 0.0041 (74.6% of max FD) (Fig. 3a). Across both regions, grid cells with functional overdispersion represented 79% of the total, with underdispersion at only 21% (Fig. 3b). Separated by region, the ratio of overdispersion to underdispersion is about 10 (90.9% / 9.1%) for temperate Japan, and about 3 (75.5% / 24.5%) for Hokkaido.

**Figure 3.**
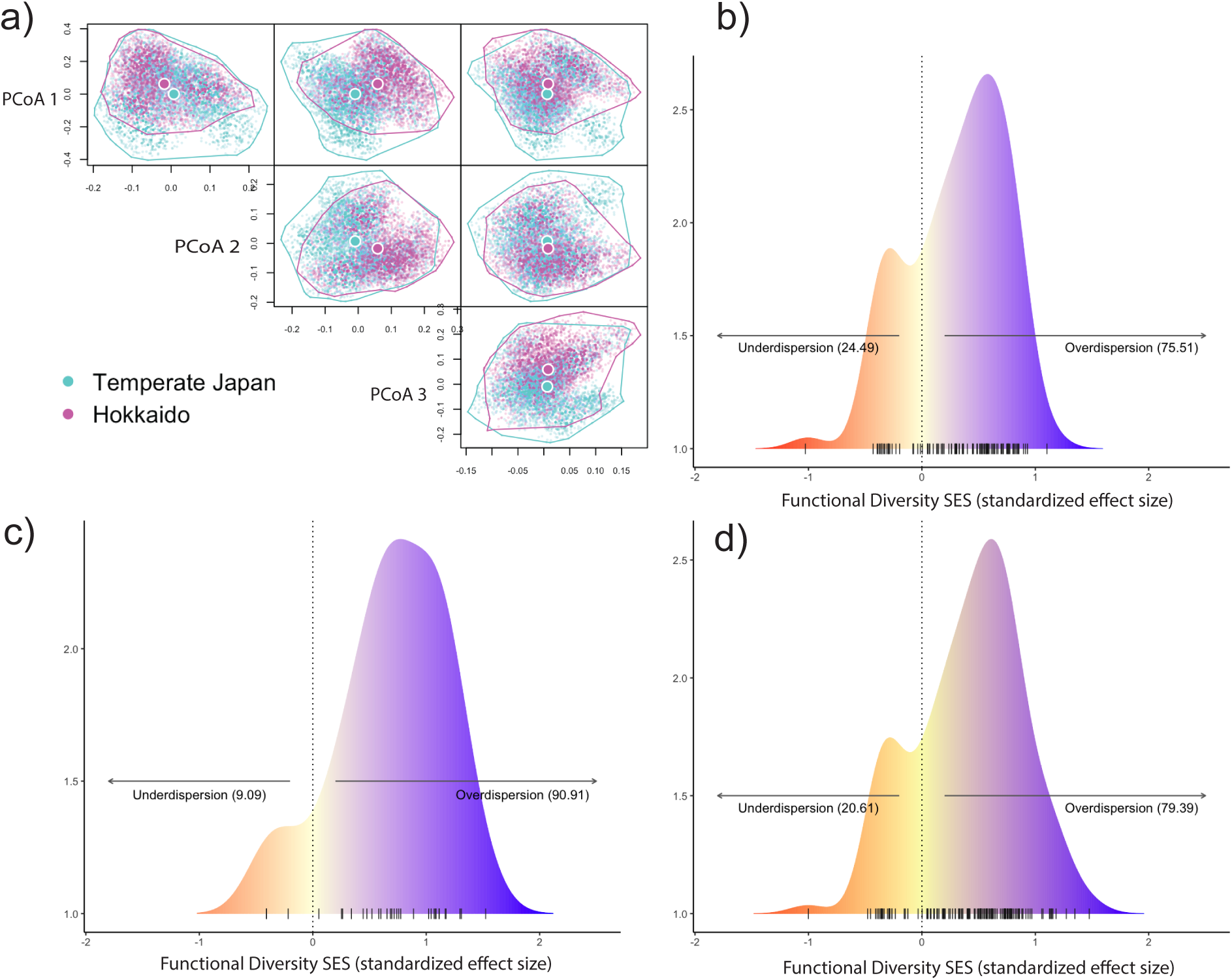
(a) Projections of trait PCoA axes with random points sampled from the kernel density hypervolume representing total functional diversity for temperate Japan (blue) and Hokkaido (orange). Points in the center with white outlines are the density centroids for each region. (b) Probability density of standardized effect size values for total functional diversity (FD_SES_) for each community in Hokkaido, (c) Temperate Japan, and (d) both. The dotted line separates values indicating functional underdispersion (<0) and overdispersion (>0).

Linear models showed a strong correlation between species richness and FD (*p* < 0.001, adjusted R^2^ = 0.52, β = 0.00048, SE = 0.000040) and no relationship with FD_SES_ (*p* = 0.71, adjusted R^2^ = -0.01, β = -0.0096, SE = 0.025), confirming that FD_SES_ can be interpreted independently of richness (Table 3). Incorporating region (temperate Japan vs. Hokkaido) as a predictor significantly improved model fit, increasing the total explained variance (*p* < 0.001, adjusted R^2^ = 0.59, ΔAIC = -22.26), revealing a strong regional effect where temperate Japan exhibited higher FD values than Hokkaido for the same number of species (Fig. S4).

**Table 3.** Results of the linear model predicting standardized effect sizes of functional diversity (FD_SES_) with predictors for species richness and region (temperate Japan or Hokkaido).

| **Response variable** | **Predictor** | **Term** | **Estimate** | **Std error** | ***p*-Value** | **Adj. R-squared** | **F-statistic** | **Global *p*-value** | **AIC** |
|---|---|---|---|---|---|---|---|---|---|
| **FD** | Species richness | Intercept | 0.00063 | 0.00022 | 0.0042* | 0.51 | 138.7 (1, 129) | < 0.001* | -1510.67 |
|  |  | Species richness | 0.00048 | 0.00040 | < 0.001* |  |  |  |  |
| **FD<sub>SES</sub>** | Species richness | Intercept | 0.45 | 0.14 | 0.0012* | -0.0066 | 0.14 (1, 129) | 0.71 | 178.38 |
|  |  | Species richness | -0.0096 | 0.023 | 0.71 |  |  |  |  |
| **FD** | Species richness + region | Intercept | 0.00051 | 0.00029 | 0.012* | 0.59 | 95.86 (2, 128) | < 0.001* | -1532.93 |
|  |  | Species richness | 0.00046 | 0.000037 | < 0.001* |  |  |  |  |
|  |  | Region (temperate Japan) | 0.00070 | 0.00014 | < 0.001* |  |  |  |  |

### Species’ contributions and intraspecific variation

Relative contribution to the total hypervolume was highest for *B. honshuensis* (16.92%), the only species distributed in both temperate Japan and Hokkaido, followed by *B. ignitus* (13.20%) and *B. d. tersatus* (11.28%) (Table 2). *Bombus ussurensis* had a contribution to the hypervolume of 0%, indicating that its traits were fully redundant. The species with the highest intraspecific variation was *B. ignitus* (0.088), followed by *B. s. albidopleuralis* (0.071) and *B. pseudobaicalensis* (0.070). Species contributions to FD and intraspecific variation for all thresholds can be found in Table S3.

Intraspecific trait dispersion differed significantly among species (ANOVA: F₁₆,₁₄₁₄ = 7.57, *p* < 0.001) and distances between species were not larger than those within species (Wilcoxon rank-sum test W = 376 *p* = 0.151), indicating significant intraspecies trait variability. There were no significant correlations between intraspecific variation, no. trait records, range area, relative FD contribution, and species richness (Table S5). Shapiro-Wilk normality test and correlation and results for all variables can be found in Tables S4 and S5, respectively.

Conspecific subspecies differed in their relative contribution to total FD across Japan. Within *B. beaticola*, the contribution of the temperate subspecies was more than double that of the Hokkaido subspecies (116% higher). However, the more narrow-ranged Hokkaido subspecies consistently contributed more than their widespread temperate counterparts for *B. ardens* (19% higher), *B. diversus* (56% higher), and *B. hypocrita* (47% higher) (Table 2).

### Functional robustness

Overall, most estimated bumblebee communities across Japan showed relatively high functional robustness to single species extinctions (0.57–0.95). Areas with highest robustness were typically those with high species richness in central Honshu and southern Hokkaido (Fig. 4), and we indeed found a strong positive relationship between the two (Spearman’s ρ = 0.83, *p* < 0.001; Table 4). Conversely, FD_SES_ showed a negative correlation (Spearman’s ρ = -0.33, *p* < 0.001).

**Figure 4.**
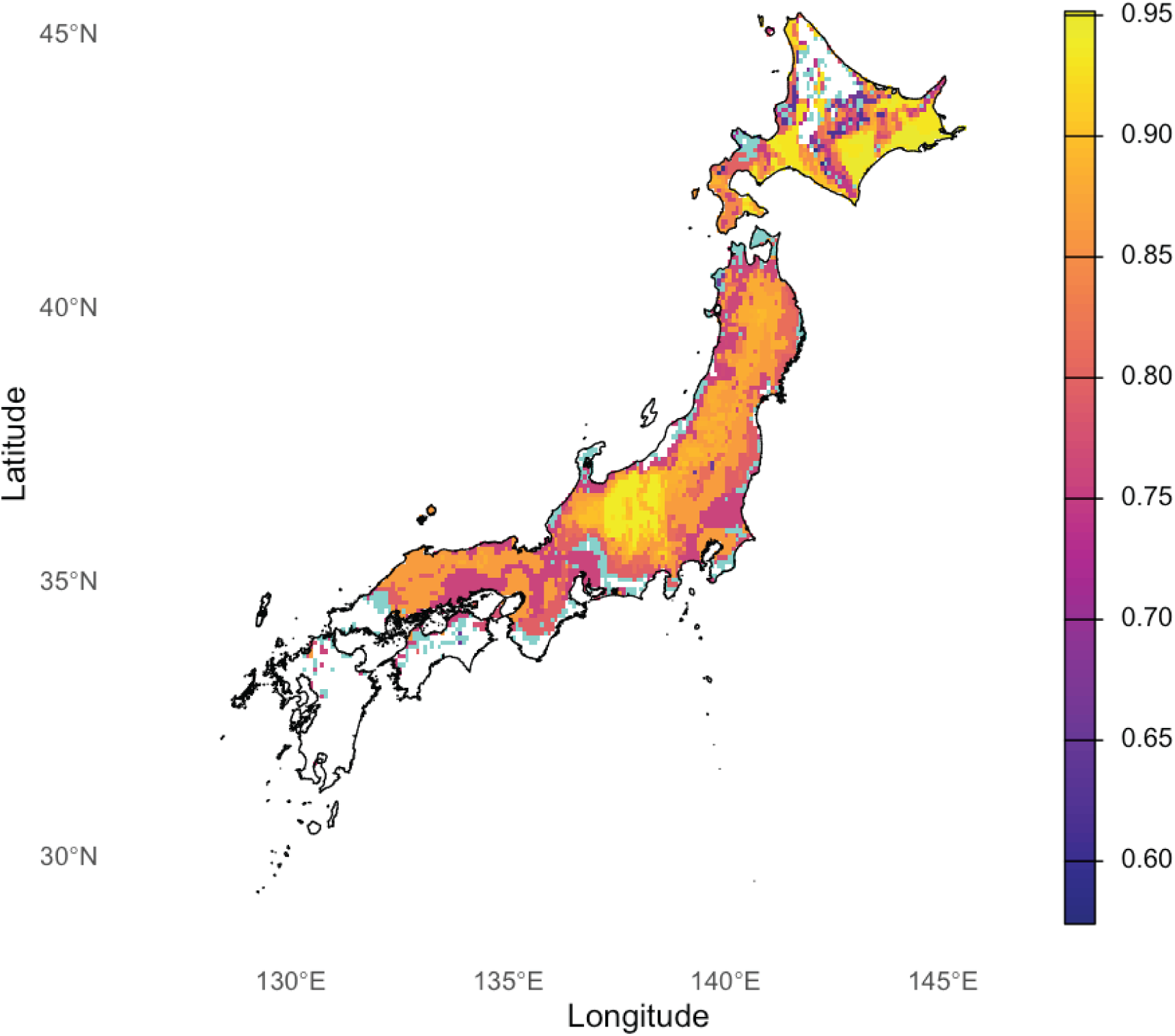
Predicted functional robustness to simulated single-species extinctions, where higher values indicate lower loss of functional diversity with perturbations, in this case derived from species extinction simulations. Areas in light blue represent those removed in this simulation due to a low sample size of one or two species after single species extinctions.

### Methodological uncertainty

Among three thresholds to convert continuous SDM predictions to binary range estimates to calculate species richness (0-, 5-, 10-percentile), there were similar broad-scale patterns for richness and FD_SES_ (Fig. 5). One notable difference is that the 0-percentile threshold led to high richness centers throughout the northeast Tohoku region, also resulting in generally high FD and FD_SES_ (Fig. S5). For species richness (maximum of 4, or 44.4% of maximum richness), uncertainty across SDM thresholds was highest in western Japan: northern Kyushu, Shikoku and Yamaguchi prefecture, as well as in central Hokkaido (Fig 5a). For FD_SES_, uncertainty was lower overall (maximum of 0.93, or 37.5% of maximum FD_SES_), but highest southwest of the foothills of the Japanese Alps and coastal areas of northeast Honshu (Fig 5b). Linear models for species richness, FD, and FD_SES_ among the three thresholds showed that uncertainty was low for the adjusted R^2^ values, and model interpretations were very similar. (Table S6).

**Figure 5.**
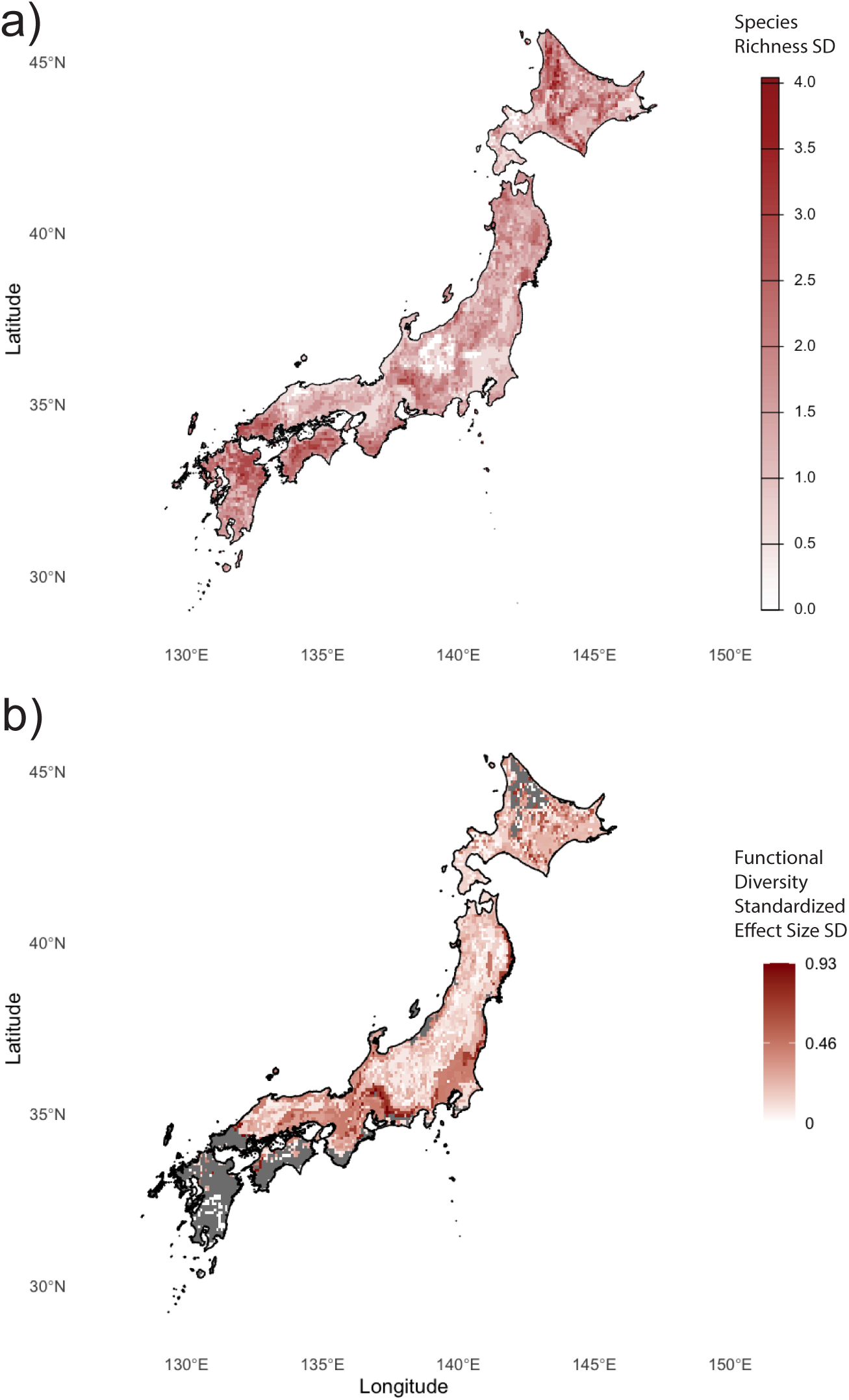
Methodological uncertainty among thresholds for species distribution models (0-, 5-, and 10-percentile). Values show standard deviation (SD) for predicted (a) species richness and (b) standardized effect sizes for functional diversity. Gray areas in (b) show where standard deviation could not be calculated either due to that grid cell having too few species for FD calculations or too few FD_SES_ estimates across thresholds.

## Discussion

Understanding how functional trait diversity (FD) varies across space and biogeographical boundaries at a macroscale is a central goal of functional biogeography and critical for predicting the geographic distribution of ecosystem services. By integrating species distribution modeling and probabilistic hypervolumes across the Japanese archipelago, we show that bumblebee communities across a biogeographical boundary with comparable species richness can differ markedly in functional diversity patterns. Whereas previous research on this system based on single traits found comparable proboscis length ranges between temperate Japan and Hokkaido (Suzuki-Ohno et al., 2024), our multidimensional framework revealed that temperate Japan occupies a larger trait space dominated by functional overdispersion, while Hokkaido exhibits a smaller trait volume with widespread high trait overlap and redundancy. Extinction simulations reflected this, showing species-poor but functionally overdispersed communities had the lowest functional robustness. Finally, evaluating taxa at the subspecific level revealed that relative contributions to total FD were not related to intraspecific trait variation or geographic range size.

The standardized effect sizes for functional diversity (FD_SES_) suggest that most bumblebee communities in Japan exhibit functional overdispersion, showing higher FD than expected under null models with randomized trait values. This pattern indicates extensive functional differentiation within communities where co-occurring species occupy distinct regions of trait space. We did observe underdispersion in lowland areas of Hokkaido, which aligns with results for Neotropical rodents, where intermediate elevations had the highest FD_SES_ and values dropped for the lowlands, perhaps due to lower habitat heterogeneity (Martín-Regalado et al., 2019). However, previous studies on other taxa and ecosystems have documented widespread functional underdispersion and redundancy, including for Neotropical bats (Presley et al., 2018), Australian flora (Andrew et al., 2021) cave spiders (Mammola et al., 2024), and tropical reef fish (Mouillot et al., 2014). The broad functional overdispersion we found for bumblebees may be explained by their high dispersal ability, enabling species with distinct functional traits to colonize and co-occur across heterogeneous environments without local trait convergence. Other studies at smaller spatial scales have found that proboscis length variation can be low for bumblebee communities (Xu et al., 2025), but perhaps macroscale FD patterns representing multiple trait variables may show higher niche partitioning in general.

The regional differences in FD_SES_ and trait space volume across regions in Japan may be driven by contrasting environmental pressures and variation in floral resource dynamics that affect plant-pollinator interactions. Functional trait space for plant taxa has been shown to interact with regions of bee trait spaces (Cantwell-Jones et al., 2025), and strong links between pollinator and floral trait diversity can promote either under- or overdispersion of FD depending on resource availability and specialization (Ishii et al., 2025). Temperate Japan and Hokkaido differ substantially in plant species composition, climate, and pollination networks (Ohara, 2009). In Hokkaido, harsher climatic conditions and a shorter flowering season likely impose strong environmental filtering, forcing co-occurring bumblebee species to share similar ecological strategies and resulting in functional underdispersion. Conversely, temperate Japan’s milder climate and higher floral diversity may relax abiotic constraints while intensifying competitive interactions, driving niche partitioning and functional overdispersion. The two regions also share no bumblebee taxa apart from *B. honshuensis* due to historical biogeographical isolation across the Tsugaru Strait. These eco-evolutionary factors likely contribute to the difference in trait space volume observed for regional communities.

Our results show that FD trends and the relationship with species richness can vary across geographical regions depending on community composition and trait distribution. We recovered an expected positive relationship between species richness and FD, but we additionally found that adding a regional term signifying either temperate Japan or Hokkaido improved model fit. Regional variation in species richness and FD relationships has also been reported in tree communities across different forest types and biogeographic regions (Andrew et al., 2021), and for mammals within the same biogeographic region (Martín-Regalado et al., 2019). Species richness is often used as a proxy for ecosystem health, yet our results demonstrate that communities with roughly equivalent richness can differ markedly in FD. These differences are particularly pronounced when species pools differ in trait space, as observed between temperate Japan and Hokkaido. Our findings therefore reinforce the importance of explicitly incorporating functional traits into biodiversity assessments and highlight the need for geographically widespread studies to better understand spatial variability in FD and ecosystem resilience.

Single-species extinction simulations indicated that functional robustness is correlated positively to species richness and negatively to FD_SES_. Species-rich communities generally exhibited higher robustness due to higher baseline redundancy. Communities with few bumblebee species yet high FD, indicating low functional overlap, are especially vulnerable to decline in function when faced with species extinctions as there are few ecologically equivalent species to buffer trait loss. These patterns highlight how consideration of both species richness and FD are crucial when identifying populations vulnerable to anthropogenic pressure to ensure stability of important ecosystem services.

Principal coordinates analysis (PCoA) of individual measurements revealed subspecific functional trait variation across the Tsugaru Strait, though the degree of divergence differed among species. Subspecies of *B. diversus* and *B. hypocrita* formed distinct, non-overlapping clusters along the primary ordination axes, whereas *B. ardens* subspecies overlapped extensively. Several conspecific subspecies showed sizeable differences in relative contribution to FD across the strait. This species-specific divergence demonstrates why resolving taxonomy below the species level is essential in functional biogeography. Macroscale assessments that treat widespread species as functionally uniform risk overlooking locally adapted, functionally unique subspecies, which can lead to underestimates of functional loss caused by regional population declines.

Intraspecific trait variation was not predictive of species’ relative contribution to FD, indicating that species with relatively low trait variability made important contributions to the trait space. Indeed, even conspecific subspecies with nearly identical levels of intraspecific trait variation diverged in their relative contributions due to differences in multivariate trait composition within their regional species pools. The role of intraspecific variation in FD studies is still widely unexplored despite its recognized importance (Palacio et al., 2025), particularly in the context of predicting vulnerability of plant-pollinator interactions under environmental changes (Cantwell-Jones et al., 2023). We did not find significant relationships for the variables of interest at the taxon level, but this may have been due to low sample size (N = 17). We did find a marginally significant negative relationship between intraspecific variation and mean richness for the species’ predicted range area. Although more data is needed, this suggests that intraspecific trait flexibility might be higher in bumblebee communities with few species, where reduced interspecific competition may allow individual species to expand their niche breadths, although resource partitioning among individuals within species can also contribute.

A key novelty of our framework is the mapping of uncertainty alongside macroscale FD estimates. Richness estimates generated from species distribution models that incorporate much uncertainty form the foundation upon which FD estimates are mapped, so it is important to run sensitivity analyses to confirm how stable results are when parameters change (Warren et al., 2025). For our results, large-scale patterns for species richness were overall highly consistent across the three thresholds, with a larger difference between the liberal 0-percentile threshold and the more conservative 5- and 10-percentile thresholds.

Areas with the highest uncertainty were concentrated along geographic and environmental range margins, such as southern areas of temperate Japan near the lower latitude limit for many bumblebee species, and in high-elevation areas of Hokkaido, where colder conditions likely constrain species persistence. Mapping this spatial uncertainty shows areas of high and low confidence for our richness and FD predictions, distinguishing genuine biogeographical shifts from range-edge modeling noise and pinpointing priority regions where additional trait and distribution sampling is needed.

## Conclusions

Although high functional diversity is often hypothesized to be beneficial for ecosystem resilience, ecological restoration, and ecosystem services, existing evidence is mostly from plant studies (Carlucci et al., 2020). For pollinators, the exact link and relationship is still uncertain with high variability across studies (Chase et al., 2023). Our results demonstrate that functional diversity can differ substantially among biogeographical regions with similar species richness and even composition at the species-level, reflecting multi-trait niche partitioning and subspecific divergence captured by accounting for intraspecific variation that species-mean approaches overlook. The observed differences in trait space among regions and subspecies raise important questions about the ecological and evolutionary drivers of functional structure in pollinator communities. The high percentage of communities with functional overdispersion we found suggests that niche differentiation might play an important role in structuring bumblebee assemblages, mediated by floral resource availability and traits, climate, and environmental constraints. There are numerous avenues for potential future work. One is to focus on investigating the capacity of plant-insect interactions to explain geographic patterns of pollinator FD and differences across elevational gradients and biogeographic regions. Another is to predict how these FD patterns will respond to future climate and land-use change, perhaps by incorporating spatial interspecific trait variation and seasonal shifts in trait expression, which are known to influence bumblebee functional structure (Cantwell-Jones et al., 2023). Such approaches should further reduce uncertainty and improve predictions of pollinator vulnerability and resilience under global change.

## Acknowledgments

We thank Yukari Suzuki-Ohno for provision of data from the Hanamaru-Maruhana Project database, methodological guidance, and edits to earlier versions of the manuscript. MMYL, FI, and JMK acknowledge funding from the Japan Society for the Promotion of Science Grant-in-Aid for Scientific Research (KAKENHI) #24K09176. MMYL additionally acknowledges funding from the Tokio Marine Kagami Memorial Foundation scholarship for ASEAN students and the Graduate Program in Data Science, Tohoku University. The authors used generative AI to improve language clarity and for debugging code. The authors reviewed and edited such content and take full responsibility for the content of the published article.

## Author Contributions

MMYL, FI, and JMK conceived the ideas for the study. MMYL, SM, and JMK designed the workflow. TY provided data on wild bumblebee occurrences, and MI and JY measured bumblebee traits. MMYL conducted the analyses with guidance from JMK. MMYL wrote the first draft of the manuscript, JMK provided critical edits, and all authors edited and approved the final version for publication.

## Data Availability Statement

All data and code used in this study is openly available and archived on Data Dryad (*will be provided with acceptance of manuscript*). We provide the citizen-science data on bumblebee occurrences from the Hanamaru-Maruhana National Census used in this study with coarser spatial resolution in the Data Dryad archive, which can also be downloaded from the Global Biodiversity Information Facility database. The fine-resolution data is proprietary but can be shared with consent by Yukari Suzuki-Ohno.

## Statement on Inclusion

The authors of this study are based in Japan and represent diversity in gender and cultural background. All authors contributed to the research and study design, ensuring that diverse perspectives were represented.

## References

1. Andrade-Silva, J., Baccaro, F. B., Prado, L. P., Guénard, B., Warren, D. L., Kass, J. M., … & Silva, R. R. (2022). A large-scale assessment of ant diversity across the Brazilian Amazon Basin: integrating geographic, ecological and morphological drivers of sampling bias. Ecography, 2022(9), e06295.

2. Andrew, S. C., Mokany, K., Falster, D. S., Wenk, E., Wright, I. J., Merow, C., Adams, V., & Gallagher, R. V. (2021). Functional diversity of the Australian flora: Strong links to species richness and climate. Journal of Vegetation Science, 32(2), e13018. 10.1111/jvs.13018

3. Blonder, B. (2016). Do hypervolumes have holes? The American Naturalist, 187(4), E93–E105.

4. Blonder, B., Morrow, C. B., Maitner, B., Harris, D. J., Lamanna, C., Violle, C., Enquist, B. J., & Kerkhoff, A. J. (2018). New approaches for delineating *n* - dimensional hypervolumes. Methods in Ecology and Evolution, 9(2), 305–319. 10.1111/2041-210X.12865

5. Blonder, B., Morrow, with contributions from C. B., Brown, S., Butruille, G., Chen, D., Laini, A., & Harris, D. J. (2024). hypervolume: High Dimensional Geometry, Set Operations, Projection, and Inference Using Kernel Density Estimation, Support Vector Machines, and Convex Hulls. https://CRAN.R-project.org/package=hypervolume

6. Buchholz, S., Gathof, A. K., Grossmann, A. J., Kowarik, I., & Fischer, L. K. (2020). Wild bees in urban grasslands: Urbanisation, functional diversity and species traits. Landscape and Urban Planning, 196, 103731. 10.1016/j.landurbplan.2019.103731

7. Cancellario, T., Miranda, R., Baquero, E., Fontaneto, D., Martínez, A., & Mammola, S. (2022). Climate change will redefine taxonomic, functional, and phylogenetic diversity of Odonata in space and time. NPJ Biodiversity, 1(1), 1.

8. Cantwell-Jones, A., Larson, K., Ward, A., Bates, O. K., Cox, T., Gibbons, C., Richardson, R., Al-Hayali, A. M. R., Svedin, J., Aronsson, M., Brannlund, F., Tylianakis, J. M., Johansson, J., & Gill, R. J. (2023). Mapping trait versus species turnover reveals spatiotemporal variation in functional redundancy and network robustness in a plant-pollinator community. Functional Ecology, 37(3), 748–762. 10.1111/1365-2435.14253

9. Cantwell-Jones, A. R., Everson, J., Bates, O., Al-Hayali, A., Allen, G., Berard, L., Celiebe, F., Egleston, S., Hudson, L., James, J., Jung, L., Kattan, M., Lejeune, R., Svedin, J., Van Brakel, S., Van Unen, M., Tylianakis, J. M., Larson, K., & Gill, R. J. (2025). Phenological turnover matters when making trait-based predictions of plant-pollinator interactions. Ecology. 10.1101/2025.01.10.632321

10. Cardoso, P., Mammola, S., Rigal, F., & Carvalho, J. (2024). BAT: Biodiversity Assessment Tools. https://CRAN.R-project.org/package=BAT

11. Carlucci, M. B., Brancalion, P. H. S., Rodrigues, R. R., Loyola, R., & Cianciaruso, M. V. (2020). Functional traits and ecosystem services in ecological restoration. Restoration Ecology, 28(6), 1372–1383. 10.1111/rec.13279

12. Chase, M. H., Fraterrigo, J. M., & Harmon-Threatt, A. (2023). Bee functional traits and their relationship to pollination services depend on many factors: A meta- regression analysis. Insect Conservation and Diversity, 16(3), 313–323. 10.1111/icad.12635

13. Dainese, M., Martin, E. A., Aizen, M. A., Albrecht, M., Bartomeus, I., Bommarco, R., … & Steffan-Dewenter, I. (2019). A global synthesis reveals biodiversity-mediated benefits for crop production. Science advances, 5(10), eaax0121.

14. De Bello, F., Botta-Dukát, Z., Lepš, J., & Fibich, P. (2021). Towards a more balanced combination of multiple traits when computing functional differences between species. Methods in Ecology and Evolution, 12(3), 443–448. 10.1111/2041-210X.13537

15. Fick, S. E., & Hijmans, R. J. (2017). WorldClim 2: New 1-km spatial resolution climate surfaces for global land areas. International Journal of Climatology, 37(12), 4302–4315.

16. Figueroa, L. L., Compton, S., Grab, H., & McArt, S. H. (2021). Functional traits linked to pathogen prevalence in wild bee communities. Scientific Reports, 11(1), 7529. 10.1038/s41598-021-87103-3

17. Fitzgerald, J. L., Ogilvie, J. E., & CaraDonna, P. J. (2022). Ecological drivers and consequences of bumble bee body size variation. Environmental Entomology, 51(6), 1055–1068.

18. Gagic, V., Bartomeus, I., Jonsson, T., Taylor, A., Winqvist, C., Fischer, C., … & Bommarco, R. (2015). Functional identity and diversity of animals predict ecosystem functioning better than species-based indices. Proceedings of the Royal Society B: Biological Sciences, 282(1801), 20142620.

19. GBIF.org. (2025). GBIF Occurrence Download. The Global Biodiversity Information Facility. 10.15468/DL.8XU3QR

20. Gérard, M., Martinet, B., Maebe, K., Marshall, L., Smagghe, G., Vereecken, N. J., Vray, S., Rasmont, P., & Michez, D. (2020). Shift in size of bumblebee queens over the last century. Global Change Biology, 26(3), 1185–1195. 10.1111/gcb.14890

21. Greenleaf, S. S., Williams, N. M., Winfree, R., & Kremen, C. (2007). Bee foraging ranges and their relationship to body size. Oecologia, 153(3), 589–596.

22. Heinrich, B. (1975). Bee flowers: a hypothesis on flower variety and blooming times. Evolution, 325–334.

23. Hijmans, R. J. (2025). terra: Spatial Data Analysis. https://CRAN.R-project.org/package=terra

24. Inoue, M. N., & Yokoyama, J. (2006). Morphological variation in relation to flower use in bumblebees. Entomological Science, 9(2), 147–159. 10.1111/j.1479-8298.2006.00162.x

25. Inoue, M. N., Yokoyama, J., & Washitani, I. (2008). Displacement of Japanese native bumblebees by the recently introduced *Bombus terrestris* (L.) (Hymenoptera: Apidae). Journal of Insect Conservation, 12(2), 135–146. 10.1007/s10841-007-9071-z

26. Inouye, D. W. (1980). The effect of proboscis and corolla tube lengths on patterns and rates of flower visitation by bumblebees. Oecologia, 45(2), 197–201. 10.1007/BF00346460

27. Ishii, H. S., Tsujimoto, S. G., Kadoya, M. B., Watanabe, Y., Kohyama, T. I., Hiraiwa, M. K., Ushimaru, A., & Kudo, G. (2025). Linkage between community assemblage of floral traits and pollinator fauna: A comparison among six geographical regions. Plant Biology, 27(4), 538–548. 10.1111/plb.70023

28. Ito, M., & Munakata, M. (1980). The bumblebees in southern Hokkaido and northernmost Honshu, with notes on Blakiston Zoogeographical Line. Low Temperature Science. Ser. B, Biological Sciences, 37, 81–105.

29. James H. Cane. (1987). Estimation of Bee Size Using Intertegular Span (Apoidea). Journal of the Kansas Entomological Society, *Vol.* 60(No. 1), 145–147.

30. Jarvis, A. (2008). Hole-filed seamless SRTM data. Http://Srtm.Csi.Cgiar.Org.

31. Kass, J. M., Muscarella, R., Galante, P. J., Bohl, C. L., Pinilla-Buitrago, G. E., Boria, R. A., Soley-Guardia, M., & Anderson, R. P. (2021). ENMeval 2.0: Redesigned for customizable and reproducible modeling of species’ niches and distributions. Methods in Ecology and Evolution, 12(9), 1602–1608. 10.1111/2041-210X.13628

32. Kass, J. M., Smith, A. B., Warren, D. L., Vignali, S., Schmitt, S., Aiello-Lammens, M. E., … & Zurell, D. (2025). Achieving higher standards in species distribution modeling by leveraging the diversity of available software. Ecography, 2025(2), e07346.

33. Kinota, K., Kesao, T., & Ito, M. (2013). The bumblebees of Japan. Hokkaido University Press.

34. Klumpers, S. G. T., Stang, M., & Klinkhamer, P. G. L. (2019). Foraging efficiency and size matching in a plant–pollinator community: The importance of sugar content and tongue length. Ecology Letters, 22(3), 469–479. 10.1111/ele.13204

35. Maebe, K., Hart, A. F., Marshall, L., Vandamme, P., Vereecken, N. J., Michez, D., & Smagghe, G. (2021). Bumblebee resilience to climate change, through plastic and adaptive responses. Global Change Biology, 27(18), 4223–4237. 10.1111/gcb.15751

36. Martín-Regalado, C. N., Briones-Salas, M., Lavariega, M. C., & Moreno, C. E. (2019). Spatial incongruence in the species richness and functional diversity of cricetid rodents. PLoS One, 14(6), e0217154.

37. Mammola, S., & Cardoso, P. (2020). Functional diversity metrics using kernel density *n* -dimensional hypervolumes. Methods in Ecology and Evolution, 11(8), 986–995. 10.1111/2041-210X.13424

38. Mammola, S., Graco-Roza, C., Ballarin, F., Hesselberg, T., Isaia, M., Lunghi, E., Mouron, S., Pavlek, M., Tolve, M., & Cardoso, P. (2024). Functional convergence underground? The scale-dependency of community assembly processes in European cave spiders. Global Ecology and Biogeography, 33(6), e13840. 10.1111/geb.13840

39. Miller-Struttmann, N. E., Geib, J. C., Franklin, J. D., Kevan, P. G., Holdo, R. M., Ebert-May, D., Lynn, A. M., Kettenbach, J. A., Hedrick, E., & Galen, C. (2015). Functional mismatch in a bumble bee pollination mutualism under climate change. Science, 349(6255), 1541–1544. 10.1126/science.aab0868

40. Ministry of the Environment, Japan. (2020). Red List of Threatened Species in Japan. https://www.env.go.jp/nature/kisho/hozen/redlist/

41. Moretti, M., Dias, A. T. C., De Bello, F., Altermatt, F., Chown, S. L., Azcárate, F. M., Bell, J. R., Fournier, B., Hedde, M., Hortal, J., Ibanez, S., Öckinger, E., Sousa, J. P., Ellers, J., & Berg, M. P. (2017). Handbook of protocols for standardized measurement of terrestrial invertebrate functional traits. Functional Ecology, 31(3), 558–567. 10.1111/1365-2435.12776

42. Mouillot, D., Villéger, S., Parravicini, V., Kulbicki, M., Arias-González, J. E., Bender, M., Chabanet, P., Floeter, S. R., Friedlander, A., Vigliola, L., & Bellwood, D. R. (2014). Functional over-redundancy and high functional vulnerability in global fish faunas on tropical reefs. Proceedings of the National Academy of Sciences, 111(38), 13757–13762. 10.1073/pnas.1317625111

43. Mouillot, D., Loiseau, N., Grenié, M., Algar, A. C., Allegra, M., Cadotte, M. W., … & Auber, A. (2021). The dimensionality and structure of species trait spaces. Ecology Letters, 24(9), 1988–2009.

44. Ohara, M. (2009). Characteristics of Ecological System. Agriculture in Hokkaido, 1–18.

45. Ollerton, J., Winfree, R., & Tarrant, S. (2011). How many flowering plants are pollinated by animals?. Oikos, 120(3), 321–326.

46. Oksanen, J., Simpson, G. L., Blanchet, F. G., Kindt, R., Legendre, P., Minchin, P. R., O’Hara, R. B., Solymos, P., Stevens, M. H. H., Szoecs, E., Wagner, H., Barbour, M., Bedward, M., Bolker, B., Borcard, D., Carvalho, G., Chirico, M., Caceres, M. D., Durand, S., … Weedon, J. (2024). vegan: Community Ecology Package. https://CRAN.R-project.org/package=vegan

47. Palacio, F. X., Callaghan, C. T., Cardoso, P., Hudgins, E. J., Jarzyna, M. A., Ottaviani, G., … & Mammola, S. (2022). A protocol for reproducible functional diversity analyses. Ecography, 2022(11), e06287.

48. Palacio, F. X., Ottaviani, G., Mammola, S., Graco-Roza, C., de Bello, F., & Carmona, C. P. (2025). Integrating intraspecific trait variability in functional diversity: An overview of methods and a guide for ecologists. Ecological Monographs, 95(2), e70024.

49. Paradis, E., & Schliep, K. (2019). ape 5.0: An environment for modern phylogenetics and evolutionary analyses in R. Bioinformatics, 35(3), 526–528. 10.1093/bioinformatics/bty633

50. Phillips, S. J., Anderson, R. P., Dudík, M., Schapire, R. E., & Blair, M. E. (2017). Opening the black box: An open-source release of Maxent. Ecography, 40(7), 887–893.

51. Phillips, S. (2021). maxnet: Fitting “Maxent” Species Distribution Models with “glmnet.” https://CRAN.R-project.org/package=maxnet

52. Presley, S. J., Cisneros, L. M., Higgins, C. L., Klingbeil, B. T., Scheiner, S. M., & Willig, M. R. (2018). Phylogenetic and functional underdispersion in Neotropical phyllostomid bat communities. Biotropica, 50(1), 135–145. 10.1111/btp.12501

53. Radosavljevic, A., & Anderson, R. P. (2014). Making better MAXENT models of species distributions: Complexity, overfitting and evaluation. Journal of Biogeography, 41(4), 629–643. 10.1111/jbi.12227

54. Roberts, D. R., Bahn, V., Ciuti, S., Boyce, M. S., Elith, J., Guillera-Arroita, G., Hauenstein, S., Lahoz-Monfort, J. J., Schröder, B., Thuiller, W., Warton, D. I., Wintle, B. A., Hartig, F., & Dormann, C. F. (2017). Cross-validation strategies for data with temporal, spatial, hierarchical, or phylogenetic structure. Ecography, 40(8), 913–929. 10.1111/ecog.02881

55. Shcheglovitova, M., & Anderson, R. P. (2013). Estimating optimal complexity for ecological niche models: A jackknife approach for species with small sample sizes. Ecological Modelling, 269, 9–17. 10.1016/j.ecolmodel.2013.08.011

56. Suzuki-Ohno, Y., Yokoyama, J., Nakashizuka, T., & Kawata, M. (2017). Utilization of photographs taken by citizens for estimating bumblebee distributions. Scientific Reports, 7(1), 11215. 10.1038/s41598-017-10581-x

57. Suzuki-Ohno, Y., Yokoyama, J., Nakashizuka, T., & Kawata, M. (2020). Estimating possible bumblebee range shifts in response to climate and land cover changes. Scientific Reports, 10(1), 19622. 10.1038/s41598-020-76164-5

58. Suzuki-Ohno, Y., Yokoyama, J., Nakashizuka, T., & Kawata, M. (2021). Bee occurrence data collected in citizen science program “ *Hanamaru-Maruhana* national census” in Japan. Ecological Research, 36(6), 1028–1036. 10.1111/1440-1703.12261

59. Suzuki-Ohno, Y., Ishihama, F., Yokoyama, J., Inoue, M. N., Nakashizuka, T., & Kawata, M. (2024). Estimating bee distributions and their functional range to map important areas for protecting bee species and their functions. Scientific Reports, 14(*1*), 12842.

60. Wand, M. P., & Jones, M. C. (1994). Kernel Smoothing. CRC Press.

61. Warren, D. L., Baumbach, L., Kass, J. M., & Voskamp, A. (2025). Uncertainty in Ecological Models. In L. O. Mearns, C. E. Forest, H. J. Fowler, R. Lempert, & R. L. Wilby (Eds.), Uncertainty in Climate Change Research (pp. 81–92). Springer Nature Switzerland. 10.1007/978-3-031-85542-9_8

62. Winfree, R., Reilly, J. R., Bartomeus, I., Cariveau, D. P., Williams, N. M., & Gibbs, J. (2018). Species turnover promotes the importance of bee diversity for crop pollination at regional scales. Science, 359(6377), 791–793.

63. Woodcock, B. A., Garratt, M. P. D., Powney, G. D., Shaw, R. F., Osborne, J. L., Soroka, J., … & Pywell, R. F. (2019). Meta-analysis reveals that pollinator functional diversity and abundance enhance crop pollination and yield. Nature communications, 10(1), 1481.

64. World Bank Group, ESMAP, & Solargis. (2019). Global Solar Atlas 2.0. World Bank Group. https://globalsolaratlas.info

65. Xu, X., Liang, H., Ren, Z. X., Maruyama, P. K., Rodrigo Rech, A., Trunschke, J., … & Wang, H. (2025). Generalised bumblebee–flower interactions demonstrate weak floral niche partitioning despite a high bee diversity. Ecography, 2025(10), e07956.

66. Zanaga, D., Van De Kerchove, R., Daems, D., De Keersmaecker, W., Brockmann, C., Kirches, G., Wevers, J., Cartus, O., Santoro, M., Fritz, S., & others. (2022). ESA WorldCover 10 m 2021 v200.

67. Zizka, A., Silvestro, D., Andermann, T., Azevedo, J., Ritter, C. D., Edler, D., Farooq, H., Herdean, A., Ariza, M., Scharn, R., Svanteson, S., Wengstrom, N., Zizka, V., & Antonelli, A. (2019). CoordinateCleaner: Standardized cleaning of occurrence records from biological collection databases. Methods in Ecology and Evolution, (10), 7. 10.1111/2041-210X.13152

68. Zurell, D., Franklin, J., König, C., Bouchet, P. J., Dormann, C. F., Elith, J., … & Merow, C. (2020). A standard protocol for reporting species distribution models. Ecography, 43(9), 1261–1277.

