## Supporting Information for "Biogeography and intraspecific trait variation shape differences in bumblebee functional diversity despite similar richness across Japan"

#### Section S1. Methods for accounting for collinearity between variables

We removed variables with high collinearity while retaining those identified as important for predicting bumblebee distributions. We did this by calculating the variance inflation factor (VIF) and removed variables with values >10 in a stepwise procedure using the R package *usdm* (Naimi et al., 2014). The variables mean temperature, mean solar radiation, and forest area were identified as important environmental factors for estimating Japan’s bumblebee distributions (Suzuki-Ohno et al., 2020), and temperature and precipitation seasonality are good predictors of floral trait variation (Basnett et al., 2025). Thus, to prevent removing variables with biological importance to bumblebees while running the VIF, we preserved annual mean temperature (bio 1), temperature seasonality (bio 4), annual precipitation (bio 12), precipitation seasonality (bio 15), global horizontal irradiation (GHI), and the land-use categories.

#### Section S2. Methods for hyperparameter tuning, evaluation, and selection for species distribution models

We built models with different combinations of feature classes, which control flexibility of the model fit: linear (L), linear-quadratic (LQ), hinge (H), and linear-quadratic-hinge (LQH); and the regularization multiplier, which penalizes model complexity: 1 (low penalization) to 5 (high penalization), in increments of 1.

For block cross-validation, we calculated the continuous Boyce index (CBI), a metric developed for presence-background SDMs that assesses the degree to which observed occurrence patterns match model predictions along a range of prediction class bins (Hirzel et al. 2006). As this method can fail for small occurrence datasets, for low-data species that used jackknife cross-validation we calculated the area under the curve (AUC), which assesses the model’s ability to discriminate between occurrence and background records. Although there are issues with using AUC as an absolute measure of performance for presence-background approaches, here we use it only for relative model comparisons for the same species (Soley-Guardia et al. 2024). For both methods we also calculated the lowest 10-percentile training omission rate, which measures the proportion of withheld occurrence records with suitability predictions lower than the 10-percentile of training occurrence predictions (Radosavljevic & Anderson 2014). First, we selected the model with the highest CBI (block) or AUC (jackknife), and to break ties we chose the model with the lowest $10^{th}$ percentile omission rate.

#### References


1. Basnett, S., Krpan, J., & Espíndola, A. (2025). Floral traits and their connection with pollinators and climate. *Annals of Botany*, *135*(1–2), 125–140. https://doi.org/10.1093/aob/mcae046
2. Hirzel, A. H., Le Lay, G., Helfer, V., Randin, C., & Guisan, A. (2006). Evaluating the ability of habitat suitability models to predict species presences. *Ecological modelling*, *199*(2), 142-152.

3. Naimi, B., Hamm, N. a s, Groen, T. A., Skidmore, A. K., & Toxopeus, A. G. (2014). Where is positional uncertainty a problem for species distribution modelling. *Ecography*, *37*, 191–203. https://doi.org/10.1111/j.1600-0587.2013.00205.x
4. Soley-Guardia, M., Alvarado-Serrano, D. F., & Anderson, R. P. (2024). Top ten hazards to avoid when modeling species distributions: a didactic guide of assumptions, problems, and recommendations. *Ecography*, 2024(4), e06852.

### Supplemental Tables

Table S1. Model evaluation results for our species distribution models run with Maxent in ENMeval to tune model complexity. We tuned the following hyperparameters: feature class (FC) and regularization multiplier (RM). Models were evaluated with spatial cross-validation and leave-one-out (i.e. jackknife) for species with low data. We report several average performance metrics: AUC is the area under the curve, CBI is the continuous Boyce index, OR 10p is the average 10-percentile omission rate, and OR 0p is the average minimum training presence omission rate. We selected an optimal model for each species based on the highest average CBI for the block method, and AUC for the jackknife method. To break ties, we chose the model with the lowest OR 10p. The region for each species is also listed, where temp. Japan is an abbreviation for temperate Japan (Honshu, Shikoku, and Kyushu).

| Species | FC | RM | AUC | CBI | OR 10p | OR 0p | Region |
| --- | --- | --- | --- | --- | --- | --- | --- |
| ***B. a. ardens*** | L | 2 | 0.68 | 0.61 | 0.1 | 0.01 | temp. Japan |
| ***B b. beaticola*** | LQH | 5 | 0.93 | 0.87 | 0.08 | 0.03 | temp. Japan |
| ***B. c. wittenburgi*** | H | 5 | 0.96 | 0.68 | 0.17 | 0.06 | temp. Japan |
| ***B. d. maruhanabachi*** | L | 2 | 0.93 | 0.76 | 0.17 | 0.13 | temp. Japan |
| ***B. d. diversus*** | L | 3 | 0.71 | 0.79 | 0.04 | 0 | temp. Japan |
| ***B. h. hypocrita*** | L | 4 | 0.8 | 0.77 | 0.11 | 0.02 | temp. Japan |
| ***B. ignitus*** | LQ | 4 | 0.81 | 0.85 | 0.07 | 0.01 | temp. Japan |
| ***B. ussurensis*** | LQ | 1 | 0.95 | N.A. | 0.11 | 0.06 | temp. Japan |
| ***B. a. sakagamii*** | LQ | 1 | 0.79 | 0.75 | 0.15 | 0.15 | Hokkaido |
| ***B. b. moshkarareppus*** | LQ | 5 | 0.72 | 0.62 | 0.25 | 0.15 | Hokkaido |

| | | | | | | | |
|---|---|---|---|---|---|---|---|
| ***B. d. tersatus*** | LQ | 5 | 0.7 | 0.59 | 0.13 | 0.03 | Hokkaido |
| ***B. h. koropokkurus*** | L | 4 | 0.77 | 0.62 | 0.07 | 0.03 | Hokkaido |
| ***B. h. sapporoensis*** | H | 4 | 0.69 | 0.67 | 0.12 | 0.02 | Hokkaido |
| ***B. pseudobaicalensis*** | L | 1 | 0.83 | 0.43 | 0.13 | 0.08 | Hokkaido |
| ***B. s. albidopleuralis*** | LQH | 2 | 0.74 | 0.63 | 0.2 | 0.2 | Hokkaido |
| ***B. yezoensis*** | H | 3 | 0.72 | 0.57 | 0.19 | 0.06 | Hokkaido |
| ***B. honshuensis*** | L | 1 | 0.85 | 0.73 | 0.07 | 0.01 | Both |

Table S2. Environmental variables retained by Maxent species distribution models for each species (1 = retained, 0 = excluded), which were tuned for optimal hyperparameter complexity. Complexity penalization is controlled by the regularization multiplier, where higher values result in more predictor variables becoming excluded from the model.

| Species | GHI | elev | built | crop | trees | bio1 | bio3 | bio4 | bio8 | bio9 | bio12 | bio15 |
|---|---|---|---|---|---|---|---|---|---|---|---|---|
| ***Bombus a. ardens*** | 1 | 1 | 1 | 1 | 1 | 1 | 1 | 1 | 1 | 1 | 1 | 1 |
| ***B. b. beaticola*** | 0 | 1 | 0 | 1 | 1 | 1 | 1 | 1 | 0 | 1 | 1 | 0 |
| ***B. c. wittenburgi*** | 0 | 1 | 1 | 0 | 1 | 0 | 1 | 1 | 0 | 0 | 1 | 0 |
| ***B. d. maruhanabachi*** | 1 | 1 | 1 | 1 | 0 | 0 | 1 | 1 | 0 | 1 | 0 | 1 |
| ***B. d. diversus*** | 0 | 1 | 1 | 1 | 0 | 0 | 1 | 1 | 1 | 0 | 1 | 1 |
| ***B. h. hypocrita*** | 0 | 1 | 1 | 1 | 1 | 0 | 1 | 1 | 0 | 1 | 1 | 1 |
| ***B. ignitus*** | 1 | 1 | 1 | 1 | 1 | 1 | 1 | 1 | 1 | 1 | 1 | 1 |
| ***B. ussurensis*** | 1 | 1 | 0 | 1 | 0 | 0 | 1 | 1 | 0 | 1 | 1 | 1 |
| ***B. a. sakagamii*** | 1 | 0 | 1 | 0 | 1 | 0 | 0 | 1 | 1 | 1 | 1 | 0 |
| ***B. b. moshkarareppus*** | 0 | 0 | 0 | 1 | 0 | 0 | 1 | 1 | 0 | 0 | 1 | 1 |
| ***B. d. tersatus*** | 1 | 0 | 0 | 1 | 1 | 1 | 0 | 1 | 0 | 1 | 1 | 1 |
| ***B. h. koropokkurus*** | 1 | 0 | 1 | 0 | 1 | 0 | 0 | 1 | 0 | 1 | 0 | 1 |
| ***B. h. sapporoensis*** | 0 | 0 | 1 | 0 | 0 | 1 | 0 | 1 | 0 | 0 | 1 | 0 |
| ***B. pseudobaicalensis*** | 1 | 1 | 0 | 0 | 1 | 1 | 1 | 1 | 1 | 0 | 1 | 1 |
| ***B. s. albidopleuralis*** | 1 | 1 | 1 | 0 | 1 | 0 | 1 | 1 | 0 | 1 | 0 | 1 |
| ***B. yezoensis*** | 0 | 0 | 0 | 0 | 1 | 0 | 1 | 0 | 0 | 1 | 0 | 0 |
| ***B. honshuensis*** | 1 | 1 | 1 | 0 | 1 | 1 | 1 | 1 | 1 | 1 | 1 | 1 |

Table S3. Species contributions to functional diversity (FD) for all three SDM thresholds (0-, 5- and 10-percentile). Columns show numbers of trait records for each species, total functional diversity loss when each species is absent estimated with species extinction simulations (FD loss), number of grid cells with predicted species presence (no. grid cells), species relative percent contribution to the total trait hypervolume (%), and species intraspecific variation. Species are ordered by relative contribution for threshold 0.05.

| Species | No. trait records | Total FD loss when species absent | | | No. grid cells with species presence | | | Relative contribution to hypervolume (%) | | | Intraspecific variation |
|---|---|---|---|---|---|---|---|---|---|---|---|
| **SDM Threshold** | | **0** | **0.05** | **0.1** | **0** | **0.05** | **0.1** | **0** | **0.05** | **0.1** | |
| ***Bombus honshuensis*** | 139 | 7.26 | 4.67 | 2.99 | 4906 | 3061 | 1985 | 18.00 | 16.92 | 15.01 | 0.059 |
| ***B. ignitus*** | 81 | 4.64 | 2.91 | 2.65 | 3882 | 2439 | 2116 | 14.56 | 13.20 | 12.51 | 0.088 |
| ***B. d. tersatus*** | 64 | 1.17 | 1.02 | 0.81 | 1134 | 1003 | 844 | 12.59 | 11.28 | 9.55 | 0.054 |
| ***B. b. beaticola*** | 127 | 2.01 | 0.84 | 0.61 | 2168 | 898 | 639 | 11.26 | 10.37 | 9.52 | 0.04 |
| ***B. yezoensis*** | 25 | 0.83 | 0.51 | 0.37 | 1034 | 644 | 456 | 9.75 | 8.72 | 8.06 | 0.063 |
| ***B. c. wittenburgi*** | 35 | 0.53 | 0.19 | 0.12 | 816 | 287 | 177 | 7.92 | 7.39 | 6.83 | 0.055 |
| ***B. d. diversus*** | 299 | 2.33 | 2.30 | 2.56 | 4080 | 3523 | 3166 | 6.96 | 7.24 | 8.08 | 0.068 |
| ***B. b. moshkarareppus*** | 5 | 0.28 | 0.22 | 0.23 | 716 | 502 | 475 | 4.75 | 4.81 | 4.78 | 0.04 |
| ***B. h. koropokkurus*** | 35 | 0.24 | 0.30 | 0.19 | 869 | 820 | 559 | 3.32 | 4.06 | 3.42 | 0.049 |
| ***B. pseudobaicalensis*** | 59 | 0.04 | 0.17 | 0.16 | 829 | 646 | 504 | 0.62 | 2.85 | 3.10 | 0.070 |
| ***B. s. albidopleuralis*** | 32 | 0.02 | 0.13 | 0.24 | 570 | 526 | 467 | 0.45 | 2.84 | 5.06 | 0.071 |
| ***B. h. sapporoensis*** | 24 | 0.41 | 0.24 | 0.26 | 1193 | 960 | 800 | 4.17 | 2.79 | 3.23 | 0.045 |
| ***B. a. sakagamii*** | 37 | 0.20 | 0.15 | 0.13 | 916 | 726 | 405 | 2.60 | 2.24 | 3.15 | 0.053 |
| ***B. h. hypocrita*** | 184 | 0.04 | 0.52 | 0.67 | 3869 | 3012 | 2430 | 0.12 | 1.90 | 2.75 | 0.063 |
| ***B. a. ardens*** | 162 | 0.35 | 0.60 | 1.01 | 4107 | 3499 | 3099 | 1.04 | 1.88 | 3.26 | 0.051 |
| ***B. d. maruhanabachi*** | 46 | 0.24 | 0.037 | 0.030 | 1585 | 275 | 172 | 1.88 | 1.50 | 1.72 | 0.037 |
| ***B. ussurensis*** | 77 | 0 | 0 | 0 | 494 | 233 | 147 | 0 | 0 | 0 | 0.036 |

Table S4. Shapiro-Wilk normality test results for all variables involved in correlation tests. Variables with p-value smaller than 0.05 do not have a normal distribution.

| **Variable** | **Shapiro-Wilk test** | | |
| --- | --- | --- | --- |
| | **df** | **W** | **p-value** |
| **No. trait records** | 17 | 0.83 | 0.0051* |
| **Relative contribution** | 17 | 0.90 | 0.06 |
| **Intraspecific variation** | 17 | 0.95 | 0.52 |
| **Species’ range area (no. grid cells)** | 17 | 0.78 | < 0.001* |
| **Mean richness for species’ range area** | 17 | 0.91 | 0.12 |
| **Robustness** | 105 | 0.93 | < 0.001* |
| **Species richness** | 105 | 0.95 | < 0.001* |
| **FD (SES)** | 105 | 0.96 | < 0.001* |

Table S5. Modeled relationships between species’ number of trait records, relative functional diversity (FD) contribution, intraspecific variation, number of grid cells in predicted range, mean richness for species’ predicted range area, functional vulnerability, species richness, and FD standardized effect size ($FD_{SES}$) are shown here. Choices for Spearman’s rank correlation or Pearson’s correlation coefficient were based on results of the Shapiro-Wilk normality test (Table S4). Degrees of freedom (df) for both tests are $N - 2$, where N is the sample size. For most tests, samples refer to number of species ($N = 17$), but for those between functional robustness, species richness, and $FD_{SES}$, samples refer to unique communities after removing those with two species after the extinction simulation ($N = 105$).

| **Variable 1** | **Variable 2** | **Spearman’s rank correlation** | | |
| --- | --- | --- | --- | --- |
| | | **df** | **rho** | ***p*-value** |
| **No. trait records** | **Relative FD contribution** | 15 | 0.048 | 0.86 |
| **Intraspecific variation** | **No. trait records** | 15 | 0.23 | 0.38 |
| **Intraspecific variation** | **Species’ range area (no. grid cells)** | 15 | 0.11 | 0.41 |
| **Relative contribution** | **Species’ range area (no. grid cells)** | 15 | 0.32 | 0.20 |
| **Functional robustness** | **Species richness** | 103 | 0.83 | $< 0.001$* |
| **Functional robustness** | $\mathbf{FD_{SES}}$ | 103 | -0.33 | $< 0.001$* |
| **Variable 1** | **Variable 2** | **Pearson’s correlation coefficient** | | |
| | | **df** | **r** | ***p*-value** |
| **Intraspecific variation** | **Relative FD contribution** | 15 | 0.36 | 0.15 |
| **Relative contribution** | **Mean richness for species’ range area** | 15 | -0.30 | 0.24 |
| **Intraspecific variation** | **Mean richness for species’ range area** | 15 | -0.43 | 0.081 |

Table S6. Results of the linear models predicting functional diversity (FD) and standardized effect sizes of functional diversity ($FD_{SES}$), with predictors for species richness and region (temperate Japan or Hokkaido) for three thresholds (0-, 5-, and 10-percentile) corresponding to those used to convert continuous species distribution model (SDM) predictions to binary range maps.

| Response variable | SDM threshold | Predictor | Term | Estimate | Standard error | p-Value | Adjusted R-squared | F-statistic (DF) | Global p-value | AIC |
|---|---|---|---|---|---|---|---|---|---|---|
| **FD** | 0 | Species richness | Intercept | 0.00081 | 0.00027 | 0.0036** | 0.52 | 93.96 (1, 86) | < 0.001*** | -1017.65 |
| | | | Species richness | 0.00046 | 0.000047 | <0.001*** | | | | |
| | 0.05 | Species richness | Intercept | 0.00063 | 0.00022 | 0.0042** | 0.51 | 138.7 (1, 129) | < 0.001*** | -1510.67 |
| | | | Species richness | 0.00048 | 0.00040 | <0.001*** | | | | |
| | 0.1 | Species richness | Intercept | 0.00073 | 0.00024 | 0.0035** | 0.46 | 101.2 (1, 117) | < 0.001*** | -1355.89 |
| | | | Species richness | 0.00047 | 0.000047 | <0.001*** | | | | |
| $\mathbf{FD_{SES}}$ | 0 | Species richness | Intercept | 0.50 | 0.16 | 0.0022** | -0.01 | 0.074 (1, 86) | 0.79 | 105.28 |
| | | | Species richness | -0.0077 | 0.028 | 0.79 | | | | |
| | 0.05 | Species richness | Intercept | 0.45 | 0.14 | 0.0012** | -0.0066 | 0.14 (1, 129) | 0.71 | 178.38 |
| | | | Species richness | -0.0096 | 0.023 | 0.71 | | | | |

| | | | | | | | | | | |
| --- | --- | --- | --- | --- | --- | --- | --- | --- | --- | --- |
| | 0.1 | Species richness | Intercept | 0.54 | 0.15 | < 0.001*** | -0.0054 | 0.365 (1, 117) | 0.55 | 166.95 |
| | | | Species richness | -0.017 | 0.028 | 0.55 | | | | |
| **FD** | 0 | Species richness + region | Intercept | 0.00053 | 0.00026 | 0.042* | 0.59 | 64.73 (2, 85) | < 0.001*** | -1032.11 |
| | | | Species richness | 0.00048 | 0.000044 | < 0.001*** | | | | |
| | | | Region (temperate Japan) | 0.00064 | 0.00015 | < 0.001*** | | | | |
| | 0.05 | | Intercept | 0.00051 | 0.00029 | 0.012* | 0.59 | 95.86 (2, 128) | < 0.001*** | -1532.93 |
| | | | Species richness | 0.00046 | 0.000037 | < 0.001*** | | | | |
| | | | Region (temperate Japan) | 0.00070 | 0.00014 | < 0.001*** | | | | |
| | 0.1 | | Intercept | 0.00064 | 0.00022 | 0.0049** | 0.56 | 75.71 (2, 116) | < 0.001*** | -1379.13 |
| | | | Species richness | 0.00045 | 0.000043 | < 0.001*** | | | | |
| | | | Region (temperate Japan) | 0.00079 | 0.00015 | < 0.001*** | | | | |

### Supplemental Figures

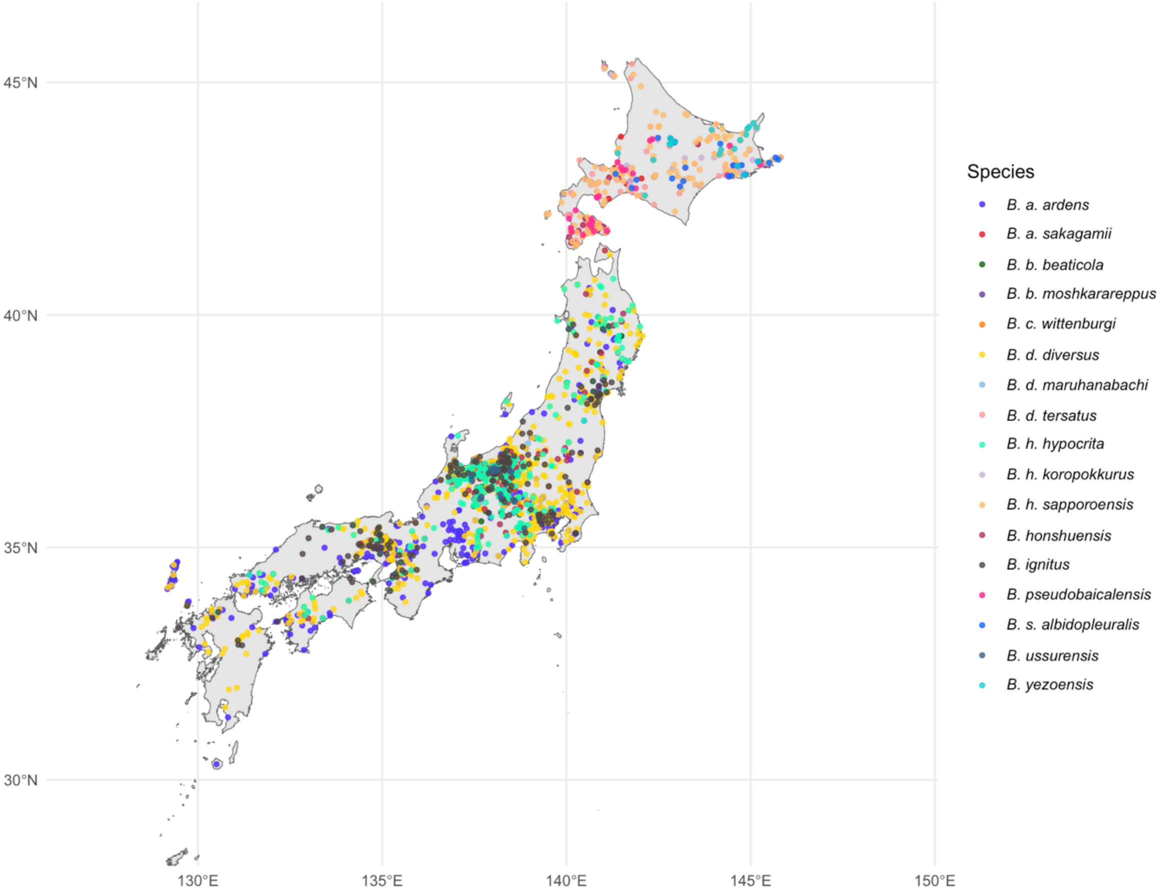


Figure S1. Occurrence points of bumblebee species and subspecies considered in this study. The Ryukyu Islands and were excluded as no bumblebee occurrence points were available.

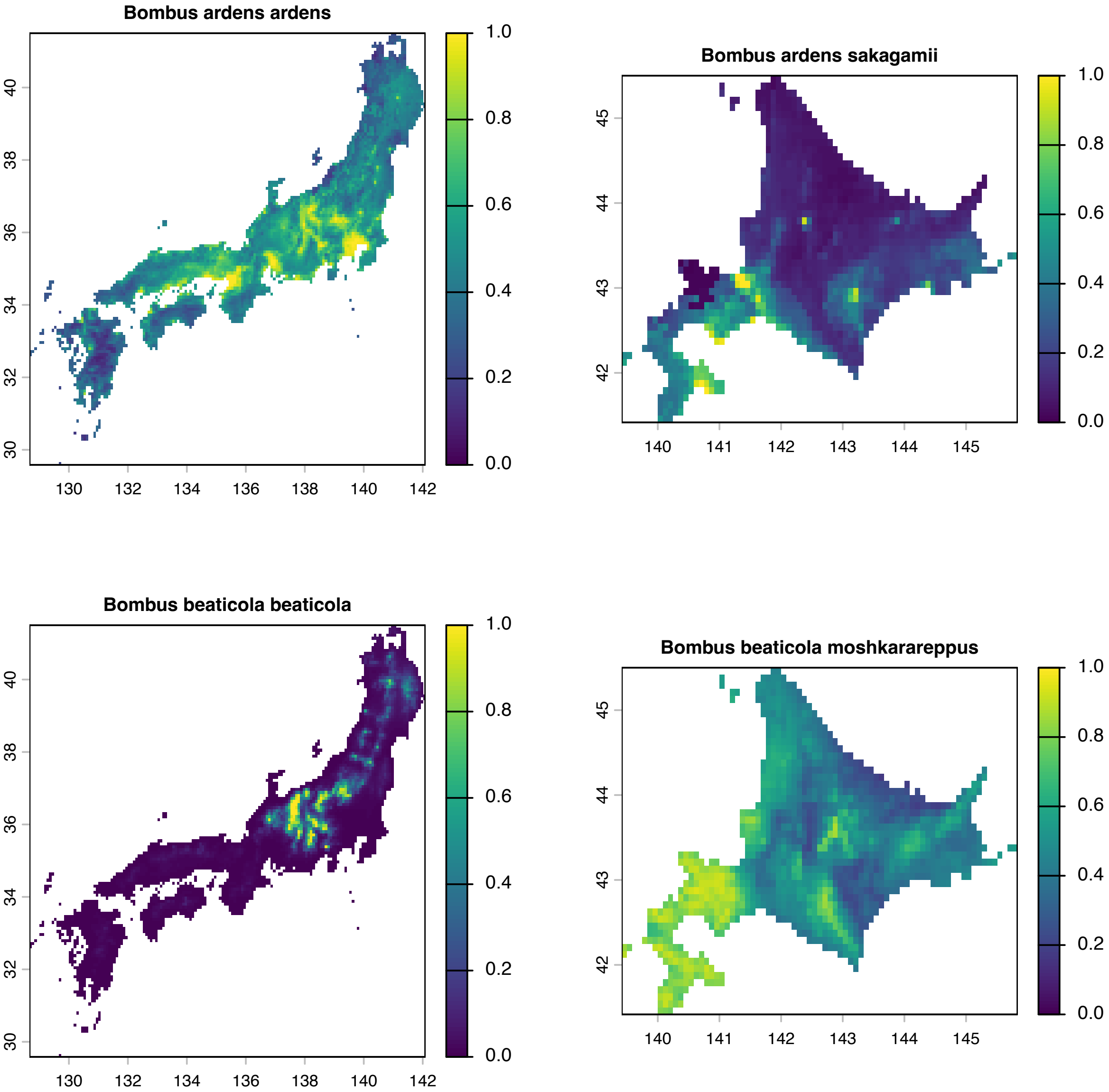

Bombus ardens ardens
40
38
36
34
32
30
130 132 134 136 138 140 142
1.0
0.8
0.6
0.4
0.2
0.0
Bombus ardens sakagamii
45
44
43
42
140 141 142 143 144 145
1.0
0.8
0.6
0.4
0.2
0.0
Bombus beaticola beaticola
40
38
36
34
32
30
130 132 134 136 138 140 142
1.0
0.8
0.6
0.4
0.2
0.0
Bombus beaticola moshkarareppus
45
44
43
42
140 141 142 143 144 145
1.0
0.8
0.6
0.4
0.2
0.0

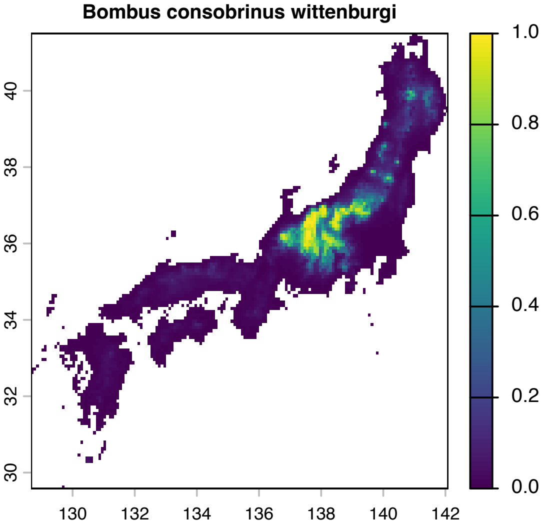

Bombus consobrinus wittenburgi
40
38
36
34
32
30
130 132 134 136 138 140 142
1.0
0.8
0.6
0.4
0.2
0.0


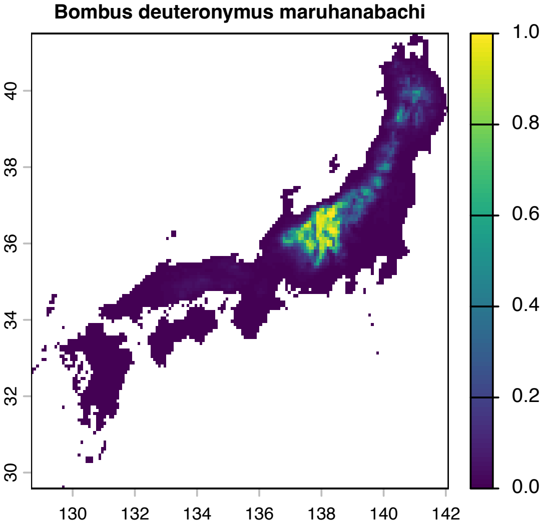

Bombus deuteronymus maruhanabachi
40
38
36
34
32
30
130 132 134 136 138 140 142
1.0
0.8
0.6
0.4
0.2
0.0


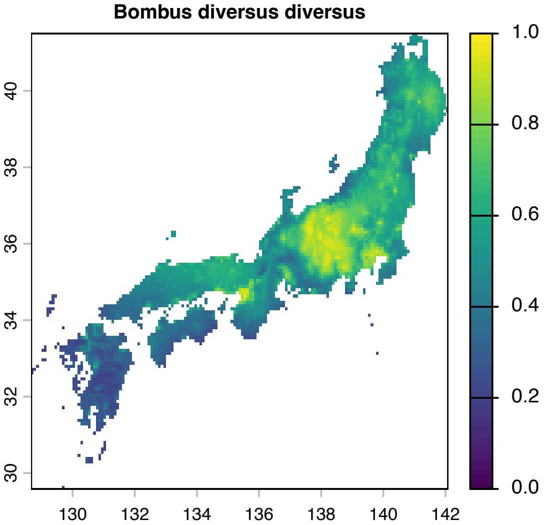

Bombus diversus diversus
40
38
36
34
32
30
130 132 134 136 138 140 142
1.0
0.8
0.6
0.4
0.2
0.0


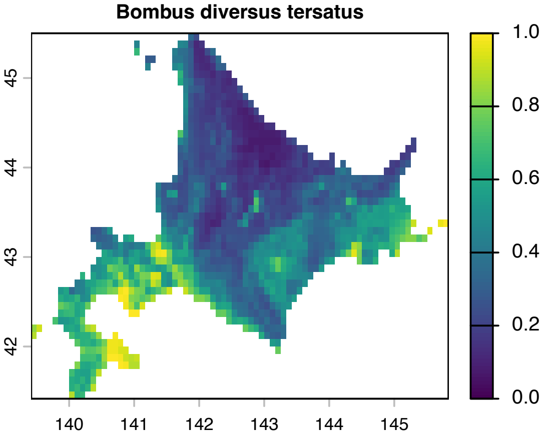

Bombus diversus tersatus
45
44
43
42
140 141 142 143 144 145
1.0
0.8
0.6
0.4
0.2
0.0

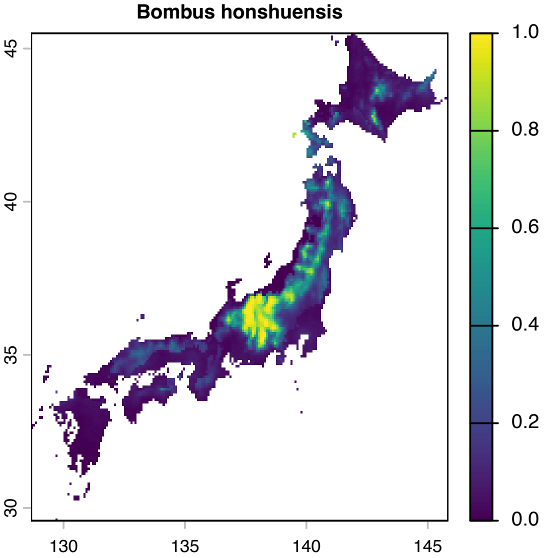

Bombus honshuensis
45
40
35
30
130
135
140
145
1.0
0.8
0.6
0.4
0.2
0.0


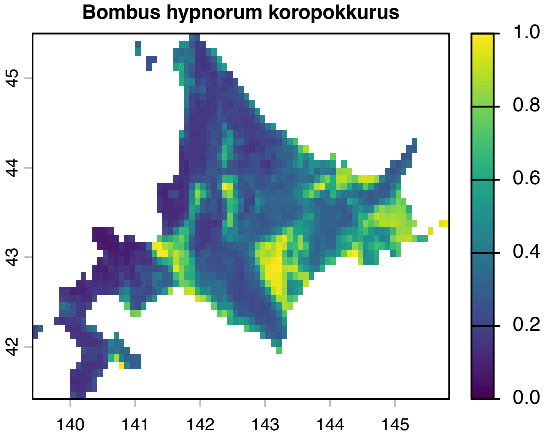

Bombus hypnorum koropokkurus
45
44
43
42
140
141
142
143
144
145
1.0
0.8
0.6
0.4
0.2
0.0


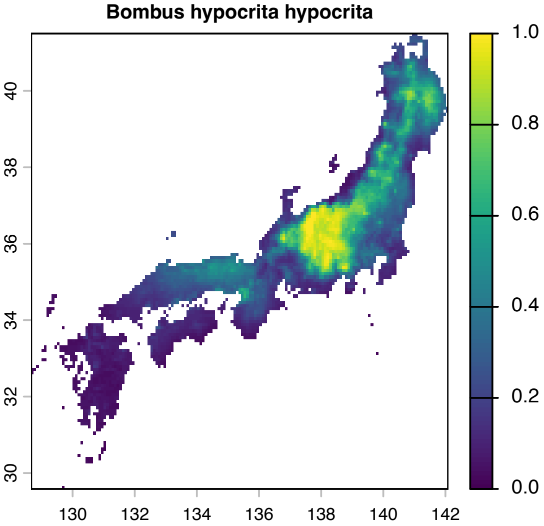

Bombus hypocrita hypocrita
40
38
36
34
32
30
130
132
134
136
138
140
142
1.0
0.8
0.6
0.4
0.2
0.0


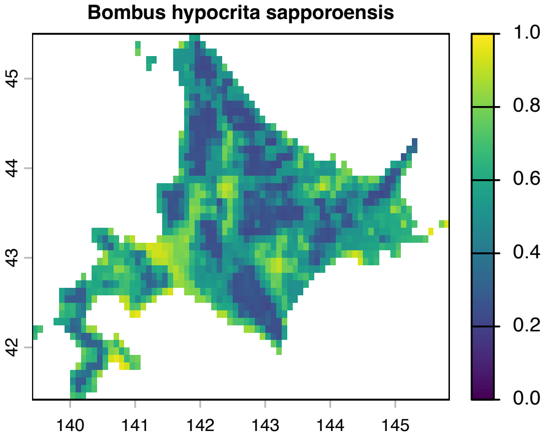

Bombus hypocrita sapporoensis
45
44
43
42
140
141
142
143
144
145
1.0
0.8
0.6
0.4
0.2
0.0


115

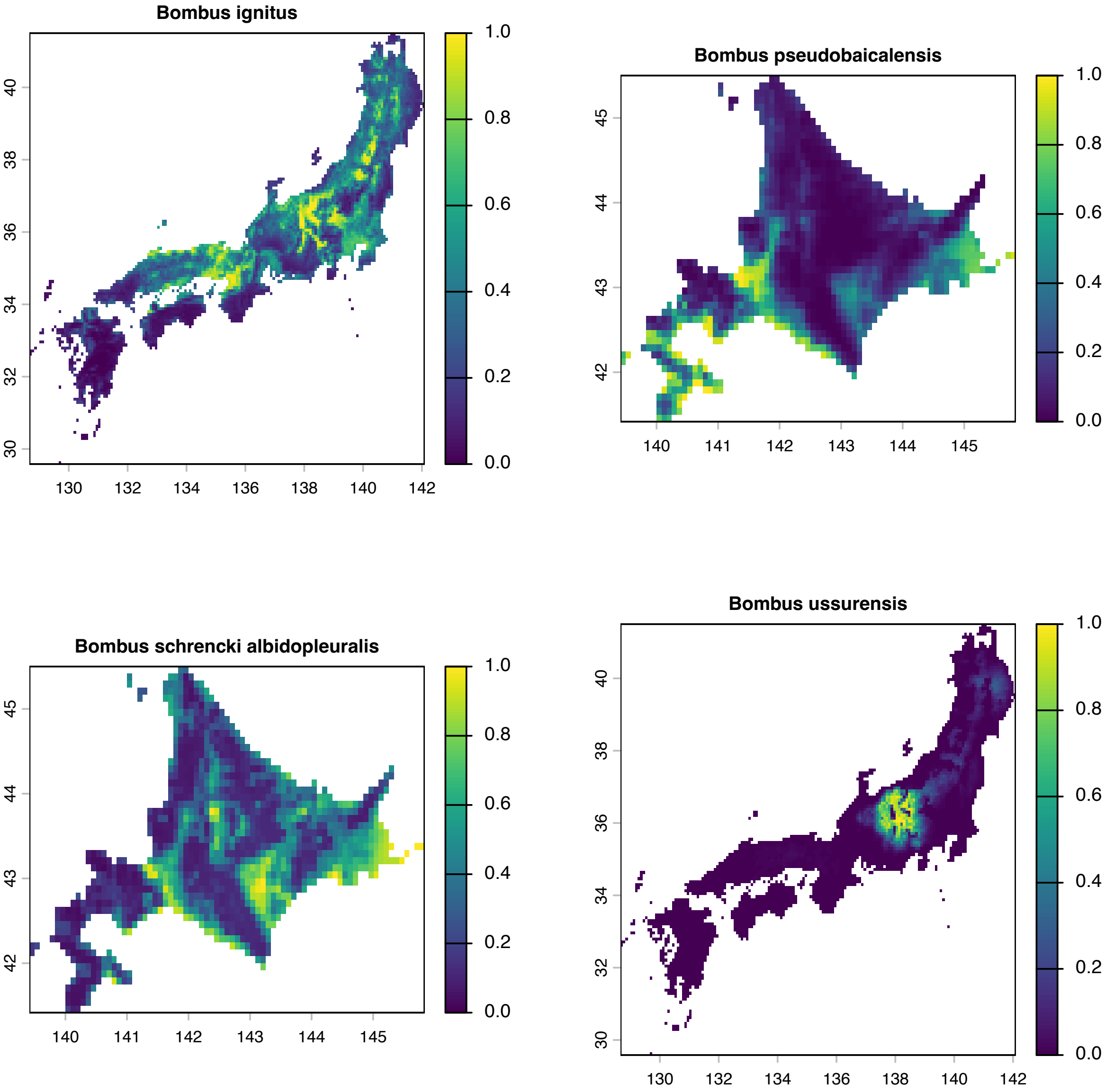

Bombus ignitus
40
38
36
34
32
30
130 132 134 136 138 140 142
1.0
0.8
0.6
0.4
0.2
0.0
Bombus pseudobaicalensis
45
44
43
42
140 141 142 143 144 145
1.0
0.8
0.6
0.4
0.2
0.0
Bombus schrencki albidopleuralis
45
44
43
42
140 141 142 143 144 145
1.0
0.8
0.6
0.4
0.2
0.0
Bombus ussurensis
40
38
36
34
32
30
130 132 134 136 138 140 142
1.0
0.8
0.6
0.4
0.2
0.0


116

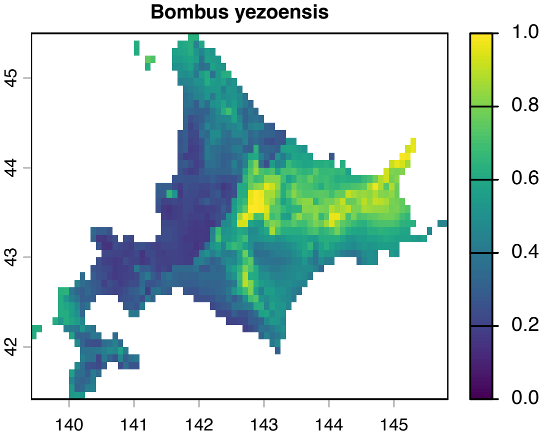


Figure S2. Maxent species distribution model predictions for all bumblebee species and subspecies in this study.

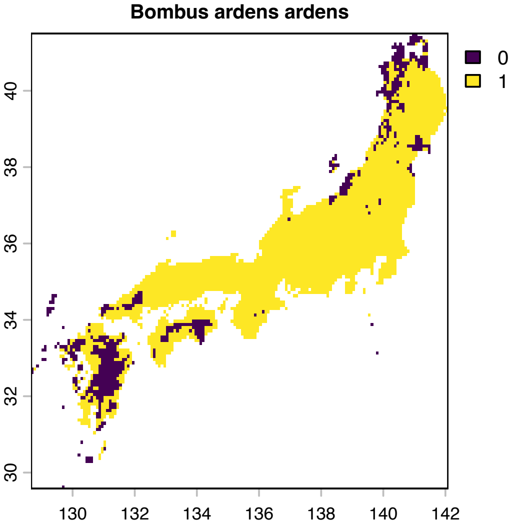

Bombus ardens ardens
0
1
40
38
36
34
32
30
130 132 134 136 138 140 142


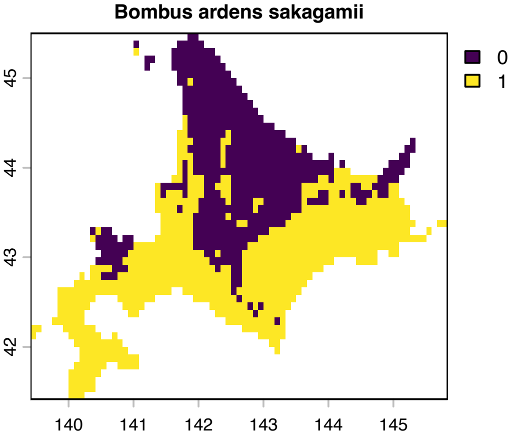

Bombus ardens sakagamii
0
1
45
44
43
42
140 141 142 143 144 145


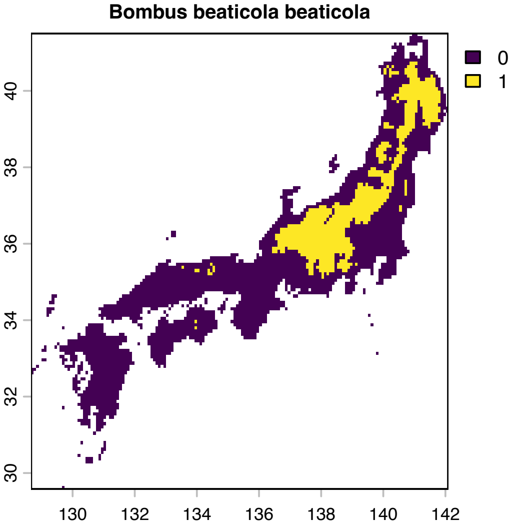

Bombus beaticola beaticola
0
1
40
38
36
34
32
30
130 132 134 136 138 140 142


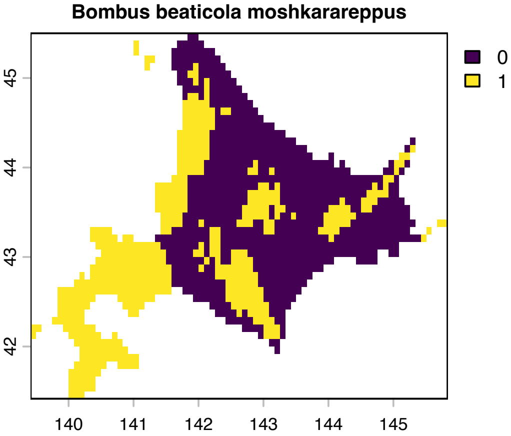

Bombus beaticola moshkarareppus
0
1
45
44
43
42
140 141 142 143 144 145


121

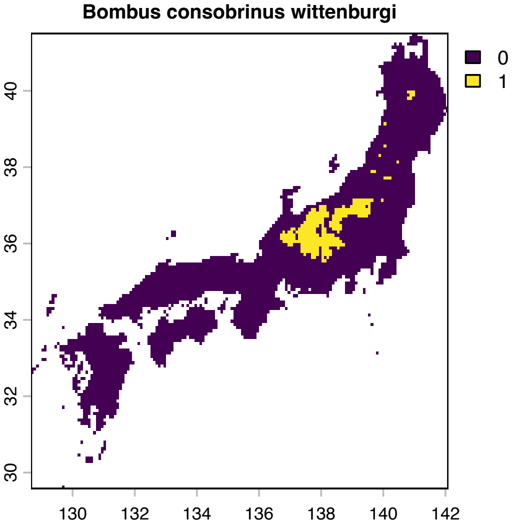

Bombus consobrinus wittenburgi
0
1
40
38
36
34
32
30
130 132 134 136 138 140 142


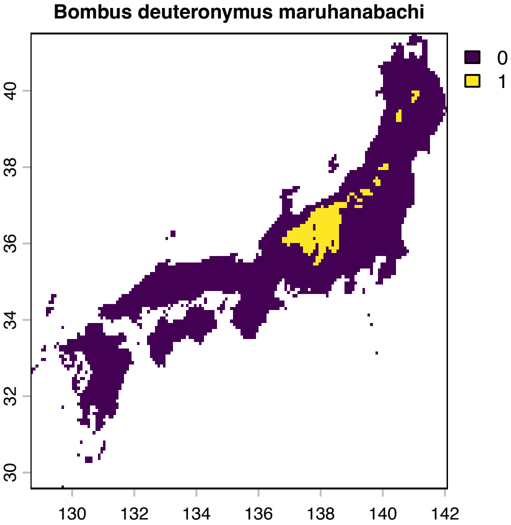

Bombus deuteronymus maruhanabachi
0
1
40
38
36
34
32
30
130 132 134 136 138 140 142


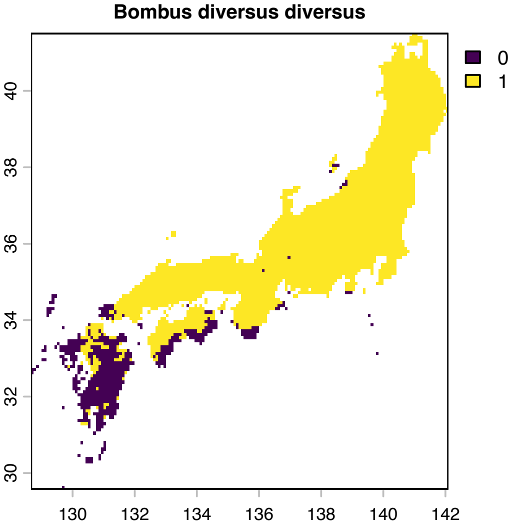

Bombus diversus diversus
0
1
40
38
36
34
32
30
130 132 134 136 138 140 142


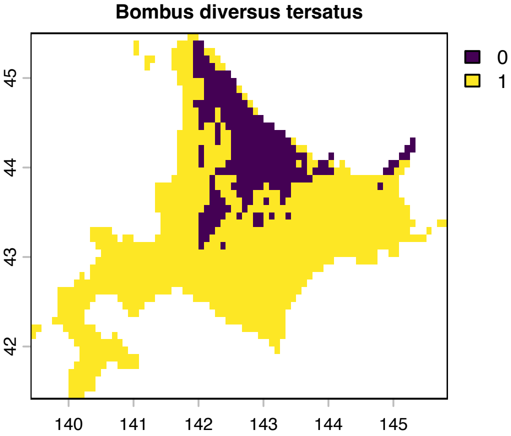

Bombus diversus tersatus
0
1
45
44
43
42
140 141 142 143 144 145

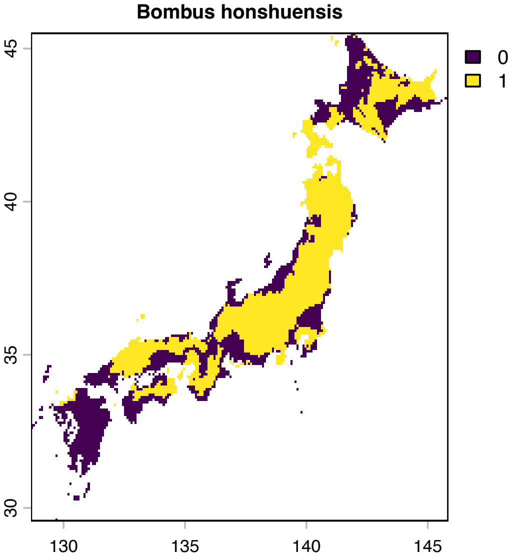

Bombus honshuensis
0
1
45
40
35
30
130 135 140 145


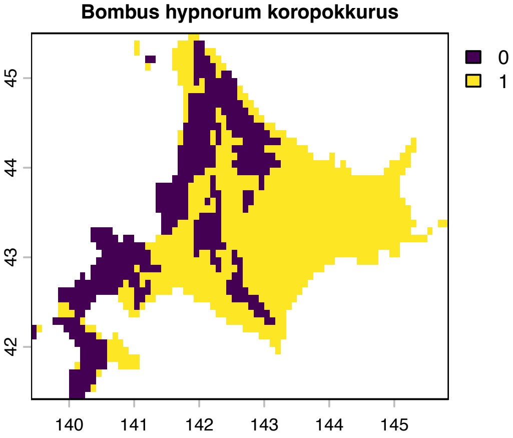

Bombus hypnorum koropokkurus
0
1
45
44
43
42
140 141 142 143 144 145


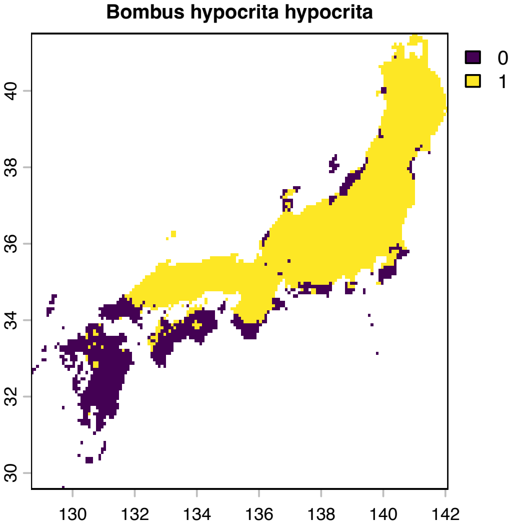

Bombus hypocrita hypocrita
0
1
40
38
36
34
32
30
130 132 134 136 138 140 142


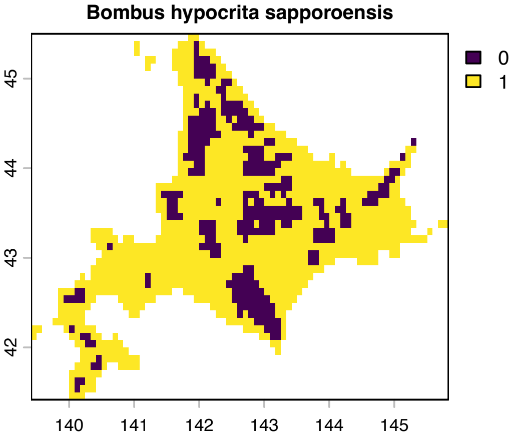

Bombus hypocrita sapporoensis
0
1
45
44
43
42
140 141 142 143 144 145


123

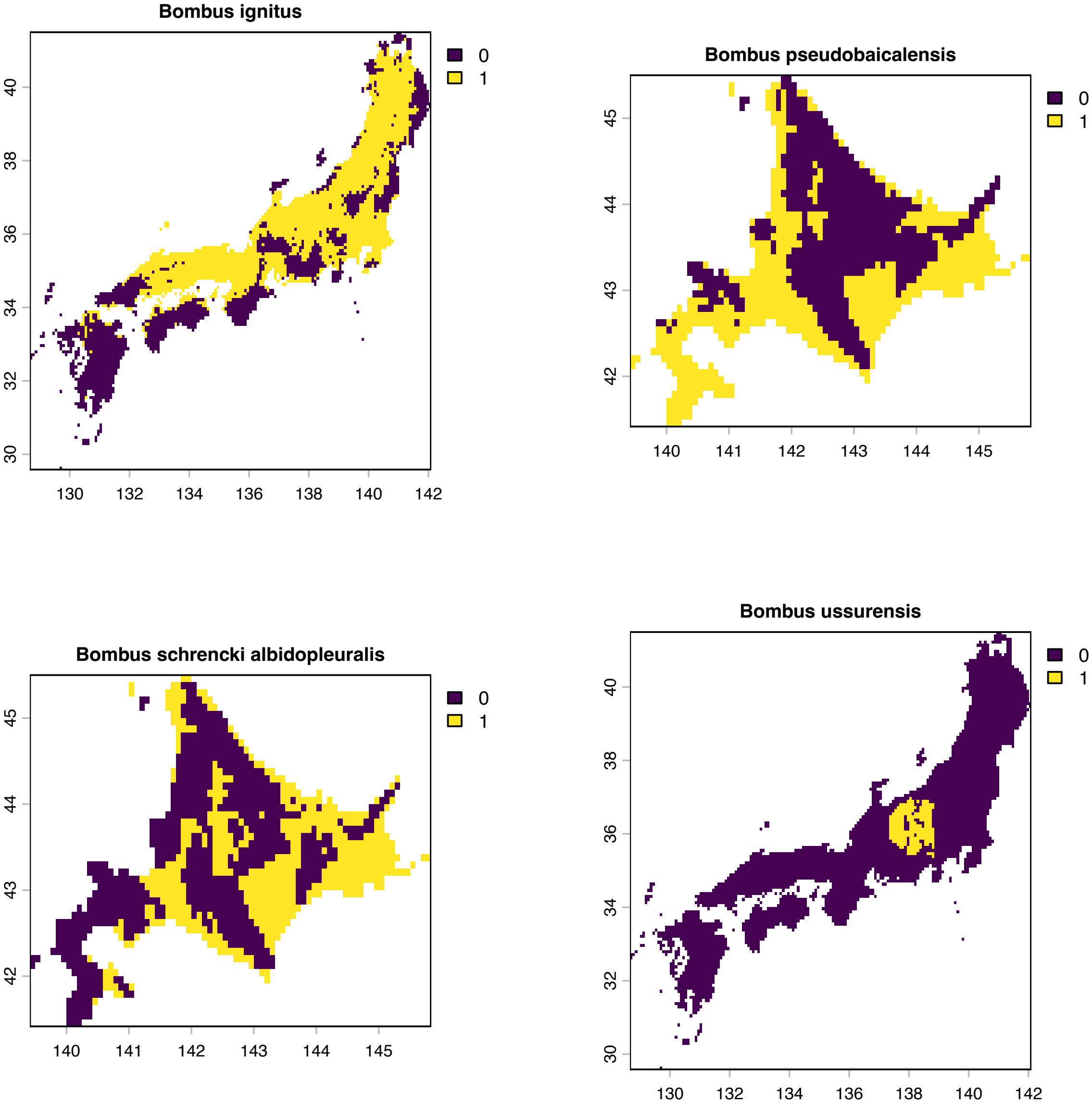

Bombus ignitus
0
1
30 32 34 36 38 40
130 132 134 136 138 140 142
Bombus pseudobaicalensis
0
1
42 43 44 45
140 141 142 143 144 145
Bombus schrencki albidopleuralis
0
1
42 43 44 45
140 141 142 143 144 145
Bombus ussurensis
0
1
30 32 34 36 38 40
130 132 134 136 138 140 142


124

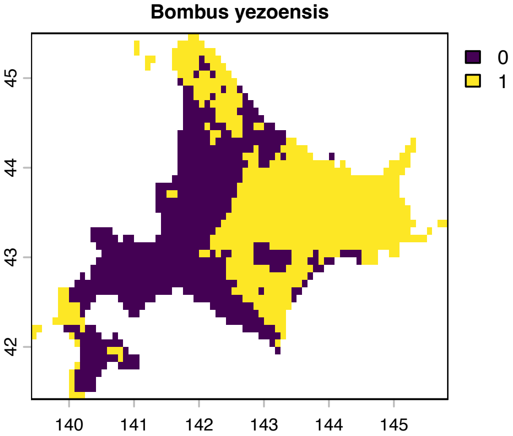


Figure S3. Predicted binary range extents (5-percentile threshold) for all bumblebee species and subspecies in this study. Yellow indicates predicted presence, and purple indicates predicted absence.

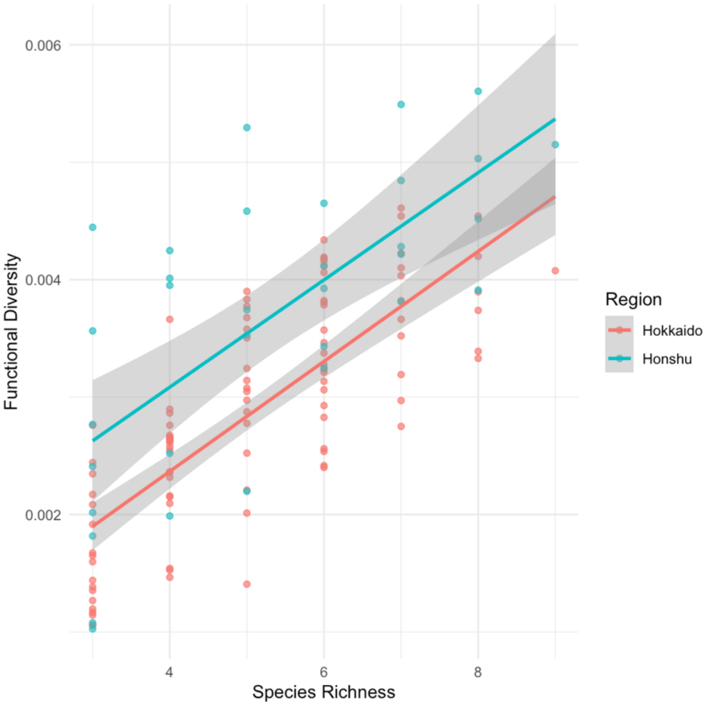


Figure S4. Results of linear model with functional diversity as response variable and predicted species richness and region as explanatory variables.

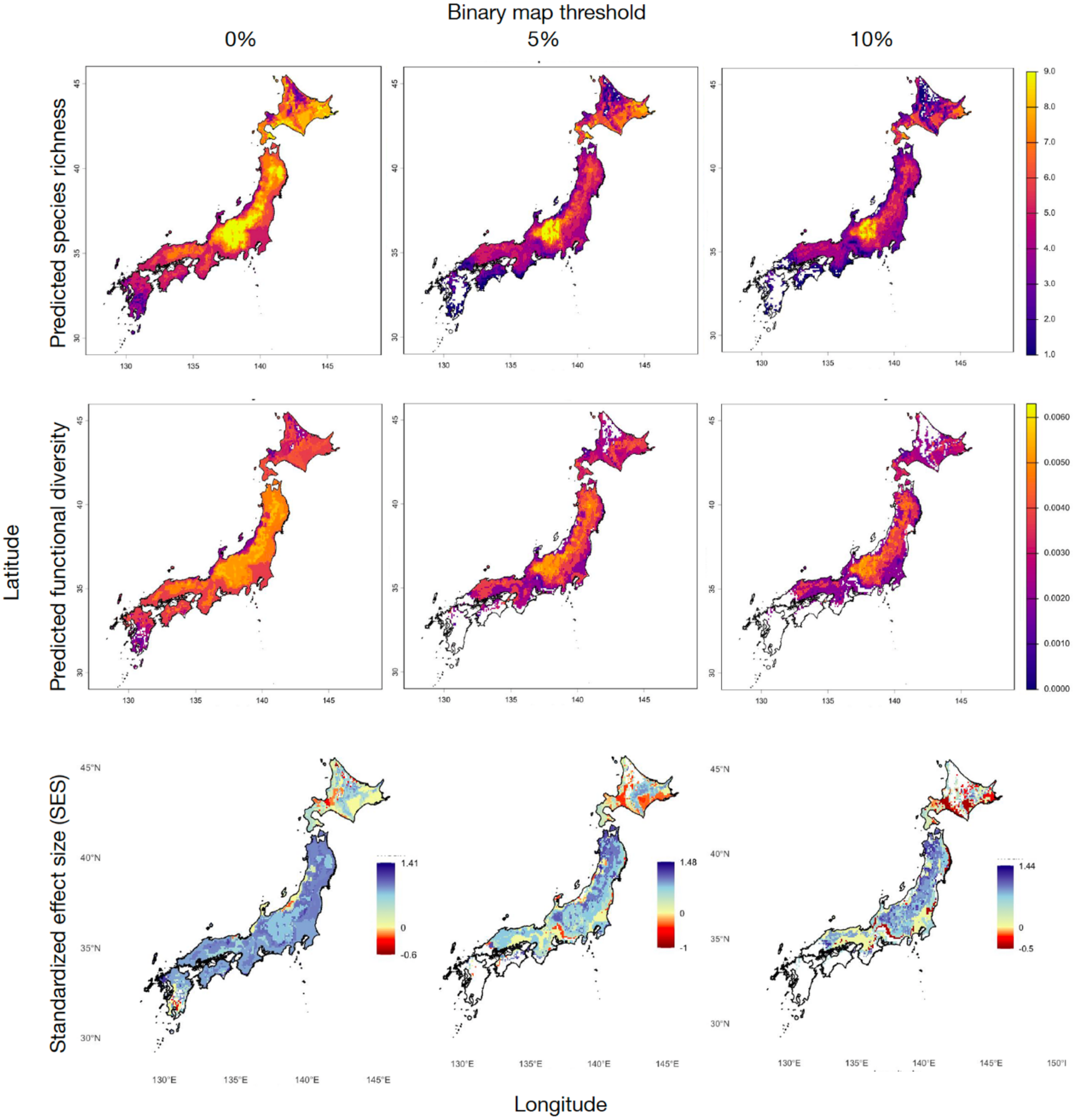


Figure S5. Predicted species richness, functional diversity, and standardized effect sizes for functional diversity ($FD_{SES}$) for each of three thresholds used to make binary range maps from continuous species distribution model predictions: 0-, 5-, and 10-percentile training omission predictions.
